# Prenatal Caloric Restriction Reduces Perineuronal Net Density, Alters Microglial and Neuronal Phenotypes, and Decreases Open-Field Activity

**DOI:** 10.64898/2026.12.26.776886

**Authors:** Kathleen E. Berta, Sarah A.F. Lutchman, Joshua C. Brumberg

## Abstract

Diet during prenatal development influences postnatal health, and inadequate maternal caloric intake has proven detrimental to offspring fitness. Adult female CD-1 mice were fed a calorically restricted diet before and throughout pregnancy. Their adult offspring were assessed for locomotor activity, cortical microglial and neuronal morphology, and perineuronal net density to evaluate the effects of prenatal caloric restriction. Prenatally restricted offspring exhibited reduced exploratory behavior in the open field compared with controls, significantly fewer perineuronal nets, and more ramified microglia. Additionally, prenatal caloric restriction was associated with altered somatic morphology in both pyramidal and non-pyramidal neurons, as well as cell-type-specific differences in dendritic length. These findings provide insight into the potential long-term neurobehavioral and neuroanatomical consequences of inadequate maternal caloric intake during pregnancy.

## 1. INTRODUCTION

Adequate food intake has long been recognized as crucial for early development, and maternal diet determines fetal health throughout pregnancy [33]. Inadequate maternal caloric intake can have lasting, adverse effects on the postnatal physical and mental health of offspring [44, 88]. Data collected from women pregnant during famines, periods marked by prenatal caloric restriction, has consistently shown that resulting offspring are prone to developing disordered body weight, cardiovascular health, and behaviors [75, 77].

Prenatal caloric restriction (pCR) in humans was comprehensively studied during the Dutch Hunger Winter of 1944-1945, where access to food was greatly restricted due to the ravages of war [6, 24]. The conditions of the Dutch Hunger Winter famine were unique, as it was abruptly imposed on a previously healthy and well-nourished population, and the event itself was followed by immediate relief [24, 63]. In addition, detailed medical records continued to be recorded throughout the famine, which allowed for the creation of long-term, follow-up studies on the affected population [63]. Fetal exposure during the Dutch Hunger Winter resulted in a curious paradox, something the Barker hypothesis first posited: an adverse prenatal environment, even one which is followed by adequate postnatal conditions, is detrimental to long-term health [12].

Though many only experienced the Dutch Hunger Winter in utero, even purely prenatal exposure directly caused lifelong chronic conditions [63]. Fetuses exposed to caloric restriction during the Dutch famine had higher risks of developing obesity, cardiovascular disorders, and attention impairments as adults [48, 70]. In births that occurred during the height of the famine, there was a high occurrence of congenital anomalies of the central nervous system, such as spina bifida, hydrocephalus, and cerebral palsy [77]. It was even discovered decades later that prenatal exposure resulted in an increased prevalence of schizophrenia and schizophrenia spectrum disorders, especially in individuals whose mothers were exposed to the famine during the periconceptional period of gestation [39]. The aftermath of the Dutch Hunger Winter was testament to the potency of restricted caloric intake in utero, as health issues associated with prenatal exposure to the famine persisted even in the presence of a good postnatal environment which extended into subsequent generations [63].

### 1.1 Effects of Maternal Caloric Restriction on Behavior

Animal models have been developed to replicate the conditions of adjusted caloric intake in utero [8, 37], and the behavioral effects of maternal caloric intake in rodents have been studied in an array of behavioral tests [21, 79, 86]. Both pCR during weaning and maternal high fat diets have resulted in higher anxiety levels in offspring [2, 42, 46, 83]. Postnatal low and high fat diets, prenatal and postnatal undernutrition, and maternal low protein diets during weaning all decreased ambulation, with animals showing less willingness to explore in the Open Field test [22, 40, 65, 66].

### 1.2 The Role of Maternal Caloric Restriction on Neuronal Development

The maturation of the rodent Barrel Cortex, which processes whisker inputs, is influenced by sensory experience during critical periods of postnatal development [17, 19, 51, 52]. There are also numerous studies on the effects of diet on neurological development. Barrel cortex development was delayed by two days in rat pups which received pre- and postnatal protein restriction [31, 52]. Maternal high fat diets given through pregnancy and throughout lactation were shown to decrease neuronal dendritic lengths and branching, leading to spine loss in pyramidal neurons and synaptic instability throughout adulthood [35, 41, 67]. Prenatal and postnatal malnutrition and postnatal high protein diets also resulted in structural alterations and changes to pyramidal neurons [15, 29, 59, 69]. Prenatal protein malnutrition significantly increased the occurrence of inhibitory postsynaptic currents facilitating the release of GABA from non-pyramidal interneurons [16]. Less research has focused on how pCR may impact the cells of the barrel cortex, an area critical to rodents’ perceptions of the external world.

### 1.3 The Role of Perineuronal Nets in Early Development

While early brain development is a period marked by susceptibility to environmental conditions, various neuroanatomical safeguards exist. Perineuronal nets (PNNs) are lattice-like structures which encapsulate the somata, proximal dendrites, and the initial axon segments of predominantly parvalbumin-expressing GABAergic interneurons (PV neurons) and some pyramidal neurons in the somatosensory cortex [51, 82]. PNNs appear between 3-5 weeks of postnatal life, and their appearance coincides with the closure of the critical period of development [23, 38, 85]. PNNs play a protective role against oxidative stress, regulate neuronal function and synaptic stability, and mediate cellular adaptation to change [11, 51, 73]. Postnatal high fat diets significantly reduced PNN staining intensity in the prelimbic prefrontal cortex (PL-PFC) and ventral orbitofrontal cortex (OFC), an attenuation which was sex and layer specific [25, 26]. An obesogenic diet also decreased numbers of hippocampal PV neurons and PNNs, a phenomenon associated with adiposity [64]. How pCR impacts PNN formation in sensory cortices is less documented.

### 1.4 The Role of Microglia in Early Development

As the resident immune cells of the CNS, microglia function as macrophages, first emerging during early embryonic development [5, 28]. Their role in brain development includes constantly scanning for potentially harmful threats and contributing to synaptic pruning [5, 61, 76]. Maternal malnutrition may increase offspring susceptibility to inflammatory factors [72, 74]. As microglia activate to regulate these inflammatory factors, they adopt an amoeboid phenotype, characterized by an enlarged cell body and retracted processes [32, 43, 80]. Postnatal and neonatal high fat consumption cause microglia to exhibit this inflamed, amoeboid phenotype [53, 78]. In contrast, microglia adopt a ramified phenotype, characterized by a smaller cell body and longer processes, when exposed to a low fat diet [9, 58].

### 1.5 Summary

Adequate caloric intake plays a crucial role in neurodevelopment, especially during early development. How pCR specifically impacts rodent behavior and the neurocytological morphology in the barrel cortex are the focuses of the present study.

## 2. MATERIALS AND METHODS

### 2.1 Animals

10 female CD-1 mice (Charles River Laboratories) aged post-natal day 30 (P30) were used as the first (F0) generation. These females were individually housed and given *ad libitum* access to food and water for 10 days after they were received at the Queens College, City University of New York vivarium to acclimate them. Mouse chow (5015 Mouse Diet, LabDiet) was used throughout this experiment and composed of 19.75% protein, 26.10% fat, and 54.15% carbohydrates. Once the females’ weights had stabilized (*M* = 23.45±1.73 g) at the end of this 10-day period and there weren’t any significant fluctuations in weight, they were reduced to 90% of their initial body weights via caloric restriction (CR). This transition to a restricted diet was done incrementally with the available food being reduced by 0.5 grams each day until the animals were given 3.5 g of food daily. Approximately 10 days later, these females were paired with 10 CD-1 males for mating. They were kept on a controlled, restricted diet during this timeframe, but not to the same extent as before mating. During this mating period, the combined portion of food was 10.5 g per breeding pair. The combined food amount was calculated from the restricted female diet and the average daily food intake of the males (1 g was added to each portion to account for variation). These pairs were separated 10 days later, and the females were once again placed on CR diets throughout their gestation periods at 4.0 g of food daily. Immediately after they each gave birth, they and their pups were placed on *ad libitum* diets. 9 of the 10 females gave birth to the secondary F1 generation with a total number of 84 pups (44 male and 40 female) and an average litter size of 9 pups per dam. This prenatally calorically restricted (pCR) F1 group was kept on an *ad libitum* diet throughout their postnatal lives.

4 additional pregnant female CD-1 mice were given *ad libitum* access to food and water before, during, and after their pregnancies, producing a total of 51 pups (29 male and 22 female) and an average litter size of 13 pups per dam. This second group of pups was also given *ad libitum* access to food and water throughout their lifespans and used as the control F1 generation.

7 additional control CD-1 female mice, which had been given *ad libitum* access to food and water prenatally and postnatally, were aged P365 upon use. These animals served as the age-matched control group for later behavioral comparisons.

All animals were handled in accordance with Queens College, CUNY (Institutional Animal Care and Use Committee protocol No. 208), and NIH regulations governing the ethical and responsible treatment of animals for biomedical research.

### 2.2 Open-Field Test

The open-field test [83] was conducted in which each mouse was allowed to explore an open arena for a 30-minute period. At the end of each trial, the mouse was taken out and returned to its home cage; the arena was thoroughly cleaned between trials. Any urine and feces left in the arena were cleaned with a wet paper towel, then the tote box and the acrylic sheet were removed and washed with Dawn Liquid Dish Soap and cold tap water. A clean tote box and acrylic sheet were set up for each trial.

The inner and outer arenas were operationally defined within the video tracking software and were of roughly equivalent areas.

12 male and 9 female F1 offspring were utilized in the open-field behavioral experiment. The ages of the pCR male mice were P380 (*N*=4), P382 (*N*=2), P384 (*N*=4), and P387 (*N*=2). The ages of the pCR female mice were P382 (*N*=5) and P387 (*N*=4). Since the pCR male and female mice were close in age and showed no behavioral differences, they were combined to form the pCR P380-387 (*N*=21) group. These animals were older than the ones used for histological analyses because experimentation was abruptly paused during the COVID-19 pandemic.

4 groups of control CD-1 mice consisting of 16 males and 16 females (aged P42 - P382) were also tested on the open-field behavioral paradigm. The tested first group was made up of 9 CD-1 mice, 6 males and 3 females, which were aged P66. The second group tested consisted of 8 CD-1 mice, 5 males and 3 females, which were aged P42. A third group tested consisted of 8 CD-1 mice, 5 males and 3 females, which were aged P49. The fourth group tested contained 7 female CD-1 mice, aged approximately P382. The control P42 and P49 mice were close in age and showed similar behavior, so they were combined into one group to form the control P42 & P49 (*N*=16) group.

Ethovision software (Noldus Inc.) was used for behavioral quantification to determine if there were differences in the amount of time mice spent in the inner arena versus the outer arena of the open-field, something which was quantified via continuous body tracking. This software was also used to calculate the total distance traveled by each mouse and their mean velocity of ambulation in the arena. The 30-minute open-field period was further divided into five-minute time blocks to determine if there were differences in the time mice spent in distance traveled and velocity moved across treatments and sexes.

### 2.3 Experimental Setup

A white polypropylene tote box (38.7 cm in length x 33.0 cm in width x 18.2 cm in height) was used as the open-field arena. To increase the contrast for the videos, a black acrylic sheet was cut to size and fitted to the dimensions of the bottom of the box. The tote box was positioned in the center of a metal table, then a monochrome Gig E camera (Basler) was secured to a thin metal pole centered 76.2 cm above the arena and connected to a Dell desktop computer equipped with Pylon Viewer (Version 5.1.0.12681, 64-Bit) to collect images at 25 frames per second. Four strips of low voltage LED lamps were positioned 124.5 cm above the top of the tote box and 61.0 cm above the camera. The LED lamps were installed to allow for the even distribution of light and ensure no shadows during video recording.

### 2.4 Detection Settings

To allow Ethovision to accurately distinguish between each mouse and the background, a random mouse was placed inside of the arena and a white rectangle was drawn over the mouse to exclude its tail. As the walls of the tote box and the mouse were both white in color, the pixel range was adjusted to 75 - 255 to make the mouse appear brighter than the background. The dynamic subtraction method was used to better differentiate the mouse from the background, which can be an issue under low light conditions [45]. In the open-field test, the cumulative time the center-point of the mouse was in the inner zone, or the outer zone were calculated and divided by the time the mouse was in the total arena. The inner zone was defined as the middle region of the arena and referred to as the inner arena while the outer zone was defined as the outer region of the arena and referred to as the outer arena adjacent to the walls of the open-field; these two zones had equivalent areas (Figure 1A). We calculated the overall activity and average and peak velocities of the total time each mouse spent exploring the open-field arena.

**Figure 1.**
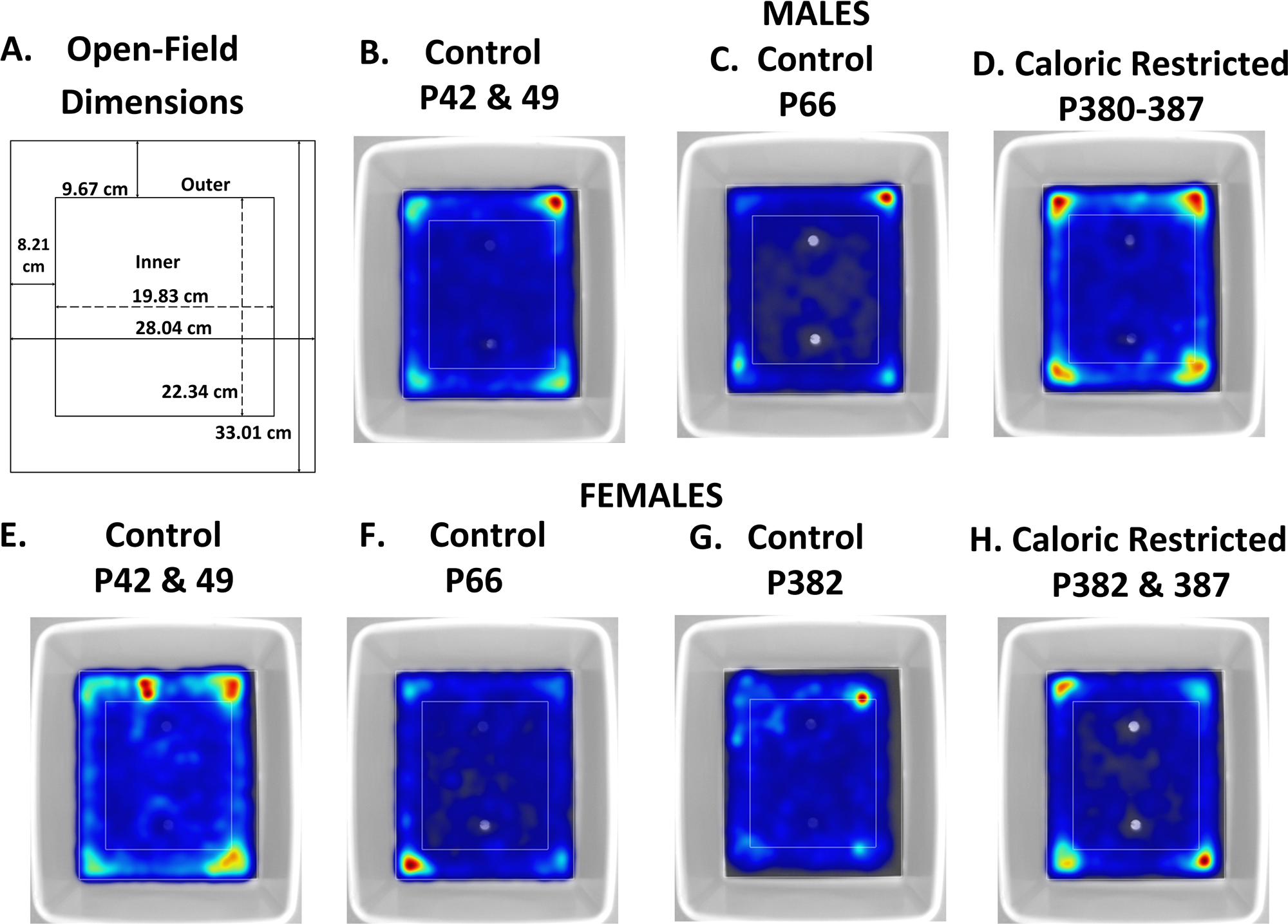
Diagram showing the arena dimensions and heat maps representing the mouse’s position in the open-field. (a) diagram showing the open-field arena dimensions. (b) heat maps representing the mean time mice spent in the open-field arena during a 30-minute habituation period, showing the mean merging method of control P42 & 49 males *N* = 10. (c) heat map showing the mean merging method of control P66 males *N* = 6. (d) heat map showing the mean merging method of prenatal CR P380-387 males *N* = 12. (e) heat map showing the mean merging method of control P42 & 49 females *N* = 6. (f) heat map showing the mean merging method of control P66 females *N* = 3. (g) heat map showing the mean merging method of control P382 females *N* = 7. (h) heat map showing the mean merging method of caloric restricted in utero P382 & 387 females *N* = 9.

### 2.5 Perfusions and Brain Sectioning

10 males and 10 females of the experimental F1 generation and 7 males and 6 females of the control F1 generation were sacrificed on P30 for immunohistochemistry (IHC). The timepoint P30 was used as it was a standard timepoint previously used in our lab and allowed for comparison. An additional 10 males and 10 females of the experimental F1 generation and 6 males and 6 females of the control F1 generation were sacrificed on P30 for Golgi-Cox Staining. Mice were first anesthetized with isoflurane (Henry Schein) and then euthanized with an intraperitoneal injection of 1 cc Euthasol (Virbac AH, Inc.) per 30 g body weight. After a waiting period for the drug to take effect, the legs and feet of the mice were gently squeezed with a pair of tweezers to ensure the mice were non-responsive to a noxious stimulus. Once it was observed that the mice were non-responsive, they were perfused with 0.9% saline, followed by 4% paraformaldehyde (PFA) dissolved in 0.01 M Phosphate buffer saline (PBS) for 10 minutes.

Brains that were to be reserved for our Golgi protocol were perfused for no more than 5 minutes so that blood vessels were still visible. Brains reserved for IHC were post-fixed in 4% PFA dissolved in 0.01 M PBS. Brains reserved for Golgi staining were placed in scintillation vials covered in aluminum foil and filled with a light-sensitive A + B solution (equal parts A and B solutions) (FD Neurotechnologies), which had been mixed 24 hours prior to the time of sacrifice.

Brains for IHC were sectioned on a vibratome (Leica VTs 1000) at 40 µm in 0.01 M PBS at the slowest cutting speed and the highest amplitude of blade movement. The backend of a glass pipette dropper was used to collect the brain slices which were placed into 24 well plates containing 0.01 M PBS and stored in a refrigerator at 4°C in 0.01M PBS.

### 2.6 Immunohistochemistry

An average of 9 brain tissue slices from the barrel cortex were selected per mouse for immunohistochemical staining. Tissue slices were first given three separate 10-minute rinses in 0.01 M PBS. Endogenous peroxidase activity was quenched with a 30-minute incubation in a mixture of hydrogen peroxide (H_2_O_2_) and methanol (CH_3_OH) in 0.01 M PBS at room temperature. For every 1,000 µL of PBS, 20 µL of H_2_O_2_ and 10 µL of CH_3_OH were used. Tissue slices were given an additional three 10-minute rinses in 0.01 M PBS after this. The slices were incubated in a cocktail of 5% Normal Goat Serum (NGS) (Vector Laboratories, catalog #S-1000-20) and 0.3-0.5% Triton-X for 1 hour. All incubations were done on an orbital shaker.

10 males and 10 females were reserved for Perineuronal Net (PNN) staining and Microglial Cell (MGC) staining. A cocktail of 2% NGS, 0.3% Triton and a 1:200 dilution of Wisteria Floribunda (WFA; Sigma, catalog# L1516-2MG) was used to label PNNs. The tissue was placed into a refrigerator and allowed to incubate for 3 days at 4°C. To label MGCs, a cocktail of 2% NGS, 0.3% Triton, and a 1:1,000 dilution of ionized calcium binding adaptor molecule 1 primary antibody (Iba-1; WAKO, catalog# 019-19741) was used. The tissue was placed into a refrigerator and allowed to incubate for 4 days at 4°C.

Following these 3-day (WFA) and 4-day (Iba-1) incubations, the slices were rinsed three times (10-minute rinses) in 0.01 M PBS. They were then incubated for 2.5 hours in the secondary antibody (biotinylated goat anti-rabbit, Vector Laboratories, catalog# BA-1000-1.5) with a 1:200 dilution and 2% NGS. Brain slices were then transferred to 0.01 M PBS and placed overnight in a refrigerator at 4°C. Brain slices were washed three times again (10-minute rinses) in 0.01 M PBS before being incubated in an avidin-biotin-complex (ABC) solution (Vector Laboratories, catalog# PK-4000) buffered with 0.01 M PBS for 1 hour. This ABC solution was made 30 minutes in advance and left at room temperature. Brain slices were given three 10-minute rinses in 0.01 M PBS again. The slices were then incubated in a solution made of 3.3’-Diaminobenzidine (DAB), H_2_O_2_, 1% Nickel Chloride (NiCl_2_), and 0.01 M PBS for 5 minutes. For every 5 mL of PBS, 1 tablet (10 mg) of DAB and 25 µL of 30% H_2_O_2_ were used. 200 µL of the 1% NiCl_2_ were added to increase the intensity of the DAB precipitation product. The solution was filtered with a syringe filter onto the slices which were left to incubate in small weighing boats. The labeled tissue slices were rinsed with three 10-minute rinses in 0.01 M PBS and placed at 4°C overnight to prepare them for mounting. Brain tissue slices were mounted onto gelatinized slides, left to dry overnight, then put through a dehydration (ethanol, EtOH series) and defatting (SafeClear II, Thermofisher) process before they were coverslipped with Permount (Sigma-Aldrich).

### 2.7 Golgi-Cox Staining Procedure

After a 12-24 hour submersion period in the A + B solution (equal parts A and B solutions) following perfusions, the A + B solution was removed and replaced with a fresh mixture of A + B solution. The brains were left in this new mixture of A+ B solution for a 13-day embedding period and stored at room temperature. Following the 13-day embedding period, the A+ B solution was removed and replaced with solution C (FD Rapid Golgi Stain Kit, FD Neurotechnologies) and stored at 4°C. The Solution C was replaced twice more within 12-24 hour intervals with fresh Solution C, the tissue still being stored at a constant 4°C. After this third change, the Solution C was replaced every seven days with fresh Solution C until the brains were cryo-sectioned for Golgi-Cox staining.

In preparation for cryo-sectioning, each brain was removed from the Solution C and a razor blade was used to carefully cut off its cerebellum. Each brain was embedded in Richard-Allan Scientific NEG-50 Frozen Section Medium to a cryostat disc plate, then placed inside a cryostat to flash freeze for 10 minutes. Each brain was quickly transferred to a **-**80°C freezer for 15 minutes, then coronally sectioned using a cryostat (Leica CM1950). 6 brains (*N* = 6), 3 male and 3 female CD-1 mice were used as a control group and 10 brains (*N* = 10), 5 male and 5 female CD-1 mice were used as a pCR group. The brains were sectioned at 250 μm to allow for whole cell reconstructions with an average of 9 brain tissue slices from the barrel cortex selected per animal. The brain slices were carefully collected using tweezers and a paintbrush and placed onto gelatinized slices. Due to how thick the tissue slices were, a solution of 3% gelatin dissolved in 0.1 M of phosphate buffer (PB) was gently applied to each brain slice with a paint brush to prevent the slices from curling and peeling off of the slides. The tissue was left to dry for four days before Golgi-Cox staining.

When they were ready to be stained, the slides were placed into a slide rack and rinsed in deionized water 2 times for 2 minutes each time. The slides were removed from the slide rack and 2 drops of a mixture containing 10 mL Solution D, 10 mL Solution E, and 20 mL deionized water were pipetted onto each brain slice. Following a 10-minute incubation period, the slides were placed back into the slide racks and rinsed 4 times in deionized water for 2 minutes each time. Brain sections were dehydrated in 30%, 50%, 75%, and 95% EtOH for 4 minutes per solution. The brain sections were finally dehydrated in absolute 100% EtOH twice for 5 minutes each, followed by a five-minute defatting period (SafeClear II, Thermofisher) process before they were coverslipped with Permount mounting medium (Sigma-Aldrich).

### 2.8 Anatomical Imaging

Neurolucida’s “manual contour mapping” tool was used to manually trace the barrel cortex and its laminae, using an online neuroanatomical atlas as reference [3].

Using an upright Olympus BX51 microscope, PNNs were quantified as a function of laminae with Stereo Investigator (MicroBrightField Bioscience). The barrel cortex and its laminar layers were identified and traced at a 4x objective (0.1 numerical aperture) for each brain slice. The magnification was increased using an oil immersion 60x objective (1.4 numerical aperture) and the layer of interest was selected. The optical fractionator probe was used to determine the estimated number of PNNs in each layer of the barrel cortex by setting the mounted thickness of the tissue section to 15 µm, something which was based on measurements made on the microscope, and selecting a randomized rotation. A counting frame of 115 µm x 115 µm and grid size of 250 µm x 250 µm were utilized. The scanned sites where PNNs were quantified were randomly chosen by StereoInvestigator. When the counting frame shifted to a randomly chosen sampling site in the layer of interest, the PNNs in that site were identified by placing a unique marker on them. Eight to ten sampling sites on average were chosen per cortical layer. Once all sampling sites in each layer were scanned and the PNNs identified, the probe run list displayed the estimated quantity of PNNs in that given layer. As PNNs were being identified with markers in the sampling sites, the probe run list was kept hidden. This kept the researcher blind to the final quantity of PNNs per layer and was done to prevent experimenter manipulation of the results. The total number of PNNs per layer were estimated using the mounted section thickness and the depth, area, and quantity of PNNs identified in the sampling sites.

Sections stained with Iba-1 for MGCs were visualized with an Olympus BX51 microscope (Olympus Life Science). A 4x objective (0.1 numerical aperture) was used to identify the barrel field and its laminae. At least three MGCs per layer were chosen based on visibility, then reconstructed under a 60x oil objective (1.4 numerical aperture) using the computer assisted reconstruction program Neurolucida (MicroBrightField Bioscience). 210 MGCs from pCR animals and 300 control MGCs were reconstructed in total (*N* = 510). During all tracing periods, the experimenter was blind to the treatment condition until all cells were accounted for. MGC morphology was quantified using Neurolucida Explorer (MicroBrightField Bioscience) and the metrics for MGC soma and processes were calculated (Table 1).

**Table 1.** Microglia Morphometrics. Mean values presented as a function of laminar location within S1. Significance within prenatal CR (*N* = 7) and control (*N* = 10) groups is indicated by * *p* < 0.05, ** *p* < 0.01, *** *p* < 0.001, **** *p* < 0.0001.

|  |  | **L2/3** | **L4** | **L5** | **L6** |
|---|---|---|---|---|---|
| **Perimeter** | **Prenatal CR** | 25.211 | 26.561 | 24.618 | 24.325* |
|  | **Control** | 27.272 | 27.589 | 26.103 | 27.887* |
| **Area** | **Prenatal CR** | 37.312* | 38.218 | 33.896 | 35.726 |
|  | **Control** | 43.567* | 41.573 | 38.313 | 40.931 |
| **FeretMax** | **Prenatal CR** | 9.757 | 10.220 | 9.434 | 8.957* |
|  | **Control** | 9.941 | 9.894 | 9.583 | 10.319* |
| **FeretMin** | **Prenatal CR** | 5.629** | 5.708* | 5.328* | 5.802 |
|  | **Control** | 6.608** | 6.408* | 5.987* | 6.084 |
| **Compactness** | **Prenatal CR** | 0.719 | 0.699 | 0.709 | 0.765 |
|  | **Control** | 0.759 | 0.750 | 0.739 | 0.706 |
| **Convexity** | **Prenatal CR** | 0.979 | 0.971 | 0.976* | 0.974* |
|  | **Control** | 0.969 | 0.959 | 0.962* | 0.958* |
| **Roundness** | **Prenatal CR** | 0.527 | 0.501 | 0.515 | 0.596 |
|  | **Control** | 0.584 | 0.573 | 0.557 | 0.507 |
| **Aspect Ratio** | **Prenatal CR** | 0.601* | 0.585 | 0.590 | 0.673 |
|  | **Control** | 0.682* | 0.667 | 0.641 | 0.604 |
| **Length Total** | **Prenatal CR** | 472.545*** | 455.573*** | 432.989*** | 337.981 |
|  | **Control** | 305.024*** | 276.978*** | 262.097*** | 280.980 |
| **Length Total Mean** | **Prenatal CR** | 75.612** | 78.859*** | 76.530** | 65.339 |
|  | **Control** | 60.212** | 56.837*** | 58.232** | 58.809 |
| **Surface Total** | **Prenatal CR** | 189.821*** | 197.058** | 172.957*** | 135.648 |
|  | **Control** | 119.614*** | 114.768** | 106.110*** | 119.431 |
| **Surface Total Mean** | **Prenatal CR** | 31.418*** | 34.771** | 30.983** | 26.959 |
|  | **Control** | 23.238*** | 23.440** | 23.557** | 24.739 |
| **Volume Total** | **Prenatal CR** | 6.638** | 7.695** | 5.854* | 4.629 |
|  | **Control** | 3.880** | 4.104** | 3.640* | 4.426 |
| **Volume Total Mean** | **Prenatal CR** | 1.208** | 1.405** | 1.086 | 0.978 |
|  | **Control** | 0.732** | 0.833** | 0.807 | 0.903 |

Golgi-Cox stained tissue slices were visualized with an Olympus BX51 microscope (Olympus Life Science). The 4x objective (0.1 numerical aperture) was used to identify the barrel field and laminae, but only neurons in layers 4 and 6 were reconstructed, considering sensory thalamocortical inputs are relayed primarily into those two layers [10]. At least three neurons were chosen per layer per tissue section and reconstructed under a 60x oil objective (1.4 numerical aperture) using the computer assisted reconstruction program Neurolucida (MicroBrightField Bioscience). A total of 39 neurons from pCR animals and 31 neurons from control animals were reconstructed. During all tracing periods, the experimenter was blind to the treatment condition until all cells were accounted for. Both inhibitory and excitatory neurons were included in the final analysis. Excitatory cells were determined by the presence of dendritic spines, pyramidal cell bodies, and clear differentiation between the apical and basilar dendrites [18, 20]. Inhibitory cells were identified based on their round soma, smooth dendrites, and multipolar dendrites [18, 20]. If a neuron could not be easily classified into either group, it was excluded from the final analysis.

Neuron morphology was quantified using Neurolucida Explorer (MicroBrightField Bioscience) and metrics for neuron soma and processes were calculated with the following parameters: perimeter (the length of the soma contour), area (the 2-dimensional cross-section within the boundaries of the soma), feret max (the largest dimension of the cell body), feret min (the smallest dimension of the cell body), compactness (ranging from 0 - 1, with 1 being the most compact shape; SQRT(4/pi=Area)/Max Diameter), convexity (ranging from 0 - 1, with 1 being perfectly convex and lacking any indentations; Convex Perimeter/Perimeter), roundness (a means to differentiate soma with small compactness values; Compactness^2), aspect ratio (ranging from 0 - 1, it is a measure of flatness with 1 being a perfect circle; feret min/feret max), tree quantity (total quantity of dendritic trees; measured per cell body and including all attached branch structures), total length (total length for all processes), length mean (average of total length), total surface area (total surface area for all processes; computed by modelling each branch segment as a frustum), surface area mean (average of total surface area), total volume (computed by modelling each branch segment as a frustum), volume mean (average of total volume), and node quantity (total quantity of all nodes on all processes).

### 2.9 Luminance Measurements

We also wanted to gauge for microglia density across layers and between our control and prenatal CR groups, so the luminance of Iba-1-stained tissue was analyzed. The 4x objective (0.1 numerical aperture) was exclusively used for making luminance measurements through Neurolucida. Digital images were captured at this magnification with an Optronics Microfire Camera and an attached PC. Exposure levels and brightness were kept constant throughout image and data collection. Neurolucida’s “manual contour mapping” tool was once again used to manually trace the barrel cortex and its laminae, using the online neuroanatomical atlas Allen Brain Atlas: Mouse Brain as reference [3]. As Neurolucida collected luminance by measuring the amount of light transmitted through the selected region of interest, we collected brightness for each layer. The brightness intensity of each layer was divided by the brightness intensity of the white matter’s corpus callosum as well as accunting for differences in square area to normalize the data. With this formula, the highest value of “1” would be equivalent to the maximum obtained brightness of a tissue slice and its regions of interest.

### 2.10 Statistical Analyses

All data for the Open-Field analyses was collected and quantified with Ethovision Version 14 software (Noldus) and statistical analysis was performed using SPSS (IBM). A paired samples t-test, independent samples t-test, multivariate analyses of variance (MANOVA), and repeated measures analysis were conducted on the collected data to establish whether the different treatment conditions significantly impacted the time, distance moved, and velocity traveled by the mice as they explored the outer and inner arenas of the open-field (significance measured at *p* < 0.05). All traced and quantified data was collected with Neurolucida Explorer (MicroBrightField Bioscience). Differences between the control and experimental groups were analyzed with MANOVAs, any obtained *p* values < 0.05 being considered statistically significant. Data are presented as population means ± one standard deviation.

## 3. RESULTS

### 3.1 Mice spent significantly more time in the outer arena during the 30-minute open-field test

The open-field test is a behavioral test typically used to study the ambulatory activity and anxiety levels of mice and rats [57]. Heat map visualizations provide a sense of where the mouse travels around the open-field arena. The mean overall open-field activity of the treatment conditions demonstrated that mice of both sexes spent more time in the outer arena than in the inner arena (Figure 1). The mean times that the control P42 & 49 mice (*N* = 16) spent in the outer (*M* = 1227.08 seconds ±46.55) and inner (*M* = 542.92 seconds ±46.64) arenas were significantly different (*p* < 0.0001). The average times the control P66 mice (*N* = 9) stayed in the outer (*M* = 1369.4 seconds ±45.94) and inner (*M* = 424.56 seconds ±43.98) arenas were also significantly different (*p* < 0.0001). Similarly, the P380 - 387 pCR mice (*N* = 21) spent significantly more time in the outer arena (*M* = 1320.53 seconds ±30.06) of the open-field compared to the inner arena (*M* = 479.28 seconds ±30.08, *p* < 0.0001). In contrast, the control P382 females (*N* = 7) showed no significant preference for either the outer or inner arenas (*M* = 919.83 seconds ±110 vs. *M* = 880.21 seconds ±110, *p > 0.05*).

### 3.2 There were no sex differences in open-field activity during the 30-minute time period, but pCR females moved less and slower

Both males and females spent significantly more time in the outer arena (Figure 2). Within group comparisons revealed no significant sex differences in time spent in the open-field, distance moved, or velocity traveled during the 30-minute period. An aged-matched comparison between pCR P382 & 387 females and control P382 females revealed that the pCR females preferred the outer arena and moved slower and less than control females during the 30-minute open-field test (Figure 3). However, within treatment comparisons revealed no statistically significant sex differences between the mean times spent in the outer and inner arenas and between the distances and velocities moved by the male and female mice during the 30-minute time period (Supplemental Figure 1).

**Figure 2.**
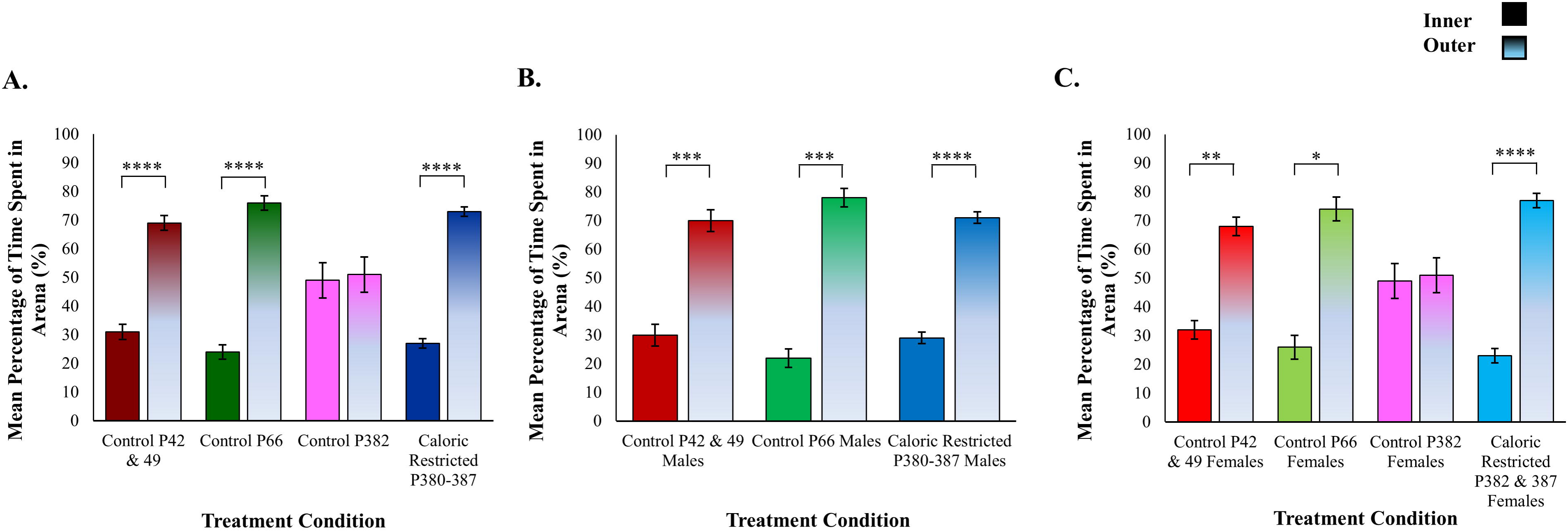
Graphs depicting the time spent in the inner and outer arenas of the open-field arena. (a) a comparison of the percentage of time each treatment condition (Control P42 & 49 *N* = 16, Control P66 *N* = 9, Control P382 *N* = 7, and prenatal CR P380-387 *N* = 21 animals) spent in the open-field. (b) a comparison of the percentage of time male mice (Control P42 & 49 *N* = 10, Control P66 *N* = 6 and prenatal CR P380-387 *N* = 12 males) spent in the open-field across treatment conditions. (c) a comparison of the percentage of time female mice (Control P42 & 49 *N* = 6, Control P66 *N* = 3, Control P382 *N* = 7 and prenatal CR P382 & 387 *N* = 9 females) spent in the open-field across treatment conditions. Bars represent population means. Error bars are set at a 95% confidence interval; * *p* < 0.05, ** *p* < 0.01, *** *p* < 0.001, **** *p* < 0.0001.

**Figure 3.**
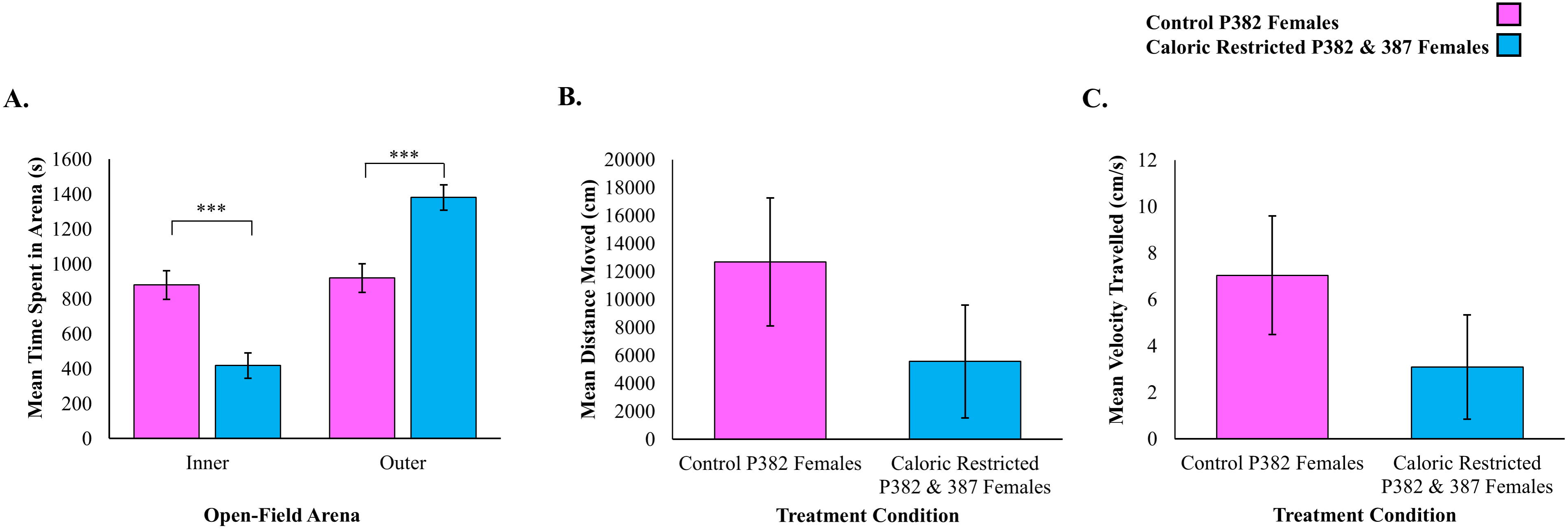
Graphs depicting the mean time, distance moved, and velocity travelled comparisons between aged-matched control P382 and prenatal CR P382 & 387 female treatment conditions in the open-field arena. (a) a comparison of the times spent by control P382 females (*N* = 7) and prenatal CR P382 & 387 females (*N* = 9) treatment conditions in the open-field. (b) a comparison of the distance moved by control P382 females and prenatal CR P382 & 387 females treatment conditions in the open-field. (c) a comparison of the velocity travelled by control P382 females and CR P382 & 387 females treatment conditions in the open-field. There were no significant interactions in the distance moved and velocity travelled by control P382 females and caloric restricted in utero P382 & 387 females treatment conditions. Bars represent population means. Error bars are set at a 95% confidence interval; * *p* < 0.05, ** *p* < 0.01, *** *p* < 0.001, **** *p* < 0.0001.

### 3.3 Male and female mice preferred the outer arena across all six five-minute time intervals

Similar results were found when we analyzed the time spent in the inner and outer arenas in 5-minute intervals (Supplemental Figure 3). Across almost all conditions and groups, except for the control P382 females and the 15-20, 20-25, and 25-30 minute time intervals of the control P66 females, mice spent significantly more time in the outer arena compared to the inner arena. In general, across conditions and sexes, the animals tended to spend most of their time in the outer arena throughout all six of the five-minute time intervals, which was also supported by the heat map data (Supplemental Figure 2).

### 3.4 Mice across the six five-minute intervals displayed decreased ambulation over time

Age-matched comparisons revealed pCR females spent significantly more time in the outer arena across all six five-minute time intervals (Figure 4A). Even though there were no statistically significant differences in the distances and velocities moved across these aged-matched treatment and sex conditions, there were trends with increasing time spent in the periphery of the open-field, resulting in decreases in the distances and velocities moved in the later time intervals (Figure 4B-C). Similar results were also observed in the five-minute time intervals across nearly all treatment and sex conditions. Greater time spent in the open-field increased the distance moved, though the velocity traveled decreased in the later time intervals (Supplemental Figure 4D-F and 4G-I). A comparison of the mean times spent in the open-field across all six five-minute time intervals revealed that, across treatment and within sex conditions, mice demonstrated a significant preference for the outer arena (Supplemental Figure 4A-C).

**Figure 4.**
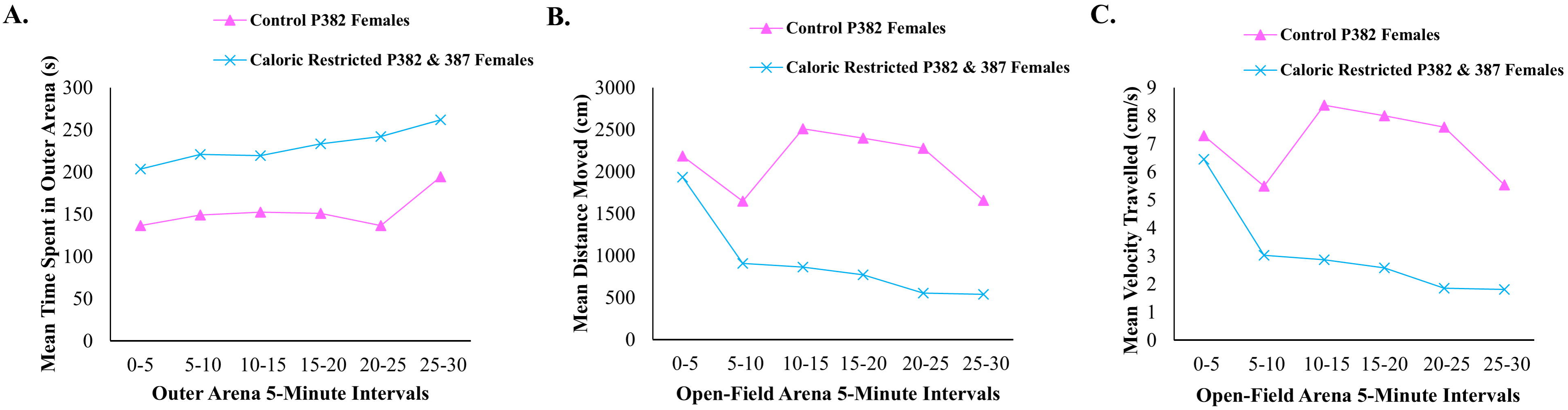
Graphs depicting the mean time, distance moved and velocity travelled comparisons between aged-matched control P382 and prenatal CR P382 & 387 female treatment conditions in the open-field arena during the six five-minute time intervals. (a) a comparison of the times spent by control P382 females (*N* = 7) and prenatal CR P382 & 387 females (*N* = 9) treatment conditions in the open-field across the six five-minute time intervals. (b) a comparison of the distance moved by control P382 females and prenatal CR P382 & 387 females treatment conditions in the open-field across the six five-minute time intervals. (c) a comparison of the velocity travelled by control P382 females and prenatal CR P382 & 387 females treatment conditions in the open-field across the six five-minute time intervals. No error bars were shown, so the lines in the graphs would not be obscured. Different markers were used to differentiate mean time points and to distinguish the different female aged-matched treatment conditions. Bars represent population means.

With the exception of the control P382 females, mice across nearly all treatment and sex conditions spent significantly more time in the outer arena during the 30-minute test. pCR mice behaved similarly to control mice by spending more time in the outer arena, but they moved less and at slower paces. Across all treatment conditions and sex conditions, the distance traveled and speed moved was pretty consistent. As in the 30-minute analysis, later time intervals were associated with reduced distances traveled and decreased velocities across conditions.

### 3.5 Perineuronal net density was attenuated by prenatal caloric restriction

Considering the parvalbumin-positive interneurons that PNNs primarily envelop display a vulnerability to early life adversity, PNNs are uniquely positioned to influence development, neuroprotection, and experience-dependent synaptic plasticity [85]. We examined the effects of maternal CR on offspring PNN density, which was quantified as a function of laminae as shown in Figure 5. WFA staining clearly identified PNNs surrounding the soma and proximal dendrites of the associated neurons in the barrel cortex (Figure 5A-C). From visual inspection alone, it was apparent that the staining was not uniform throughout the cortical layers and that the number of PNNs varied as a function of cortical laminae (Figure 5). Our subsequent laminae-based quantification confirmed this, with layer 4 typically having the highest density of PNNs and layer 1 always having the lowest density. There was an overall 13.32% decrease in PNN density, measured by net density, in pCR pups compared to control pups (*M* = 49.45±4.03 vs *M* = 64.64±5.59, *F* (5,24) = 4.15, *p* < 0.01). When the pCR and control tissue samples were compared by layer, significant differences in PNN density were found in layers 2 and 3 (*M* = 49.44±3.92 vs *M* = 65.48±4.74, *F* (5,24) = 16.03, *p* < 0.01), 4 (*M* = 101.22±7.07 vs *M* = 123.71±8.56, *F* (5,24) = 22.49, *p* < 0.05), and 5 (*M* = 61.01±4.70 vs *M* = 89.53±5.70, *F* (5,24) = 28.51, *p* < 0.001) with pCR mice possessing a significantly lower PNN density across all these cortical layers (Figure 5D).

**Figure 5.**
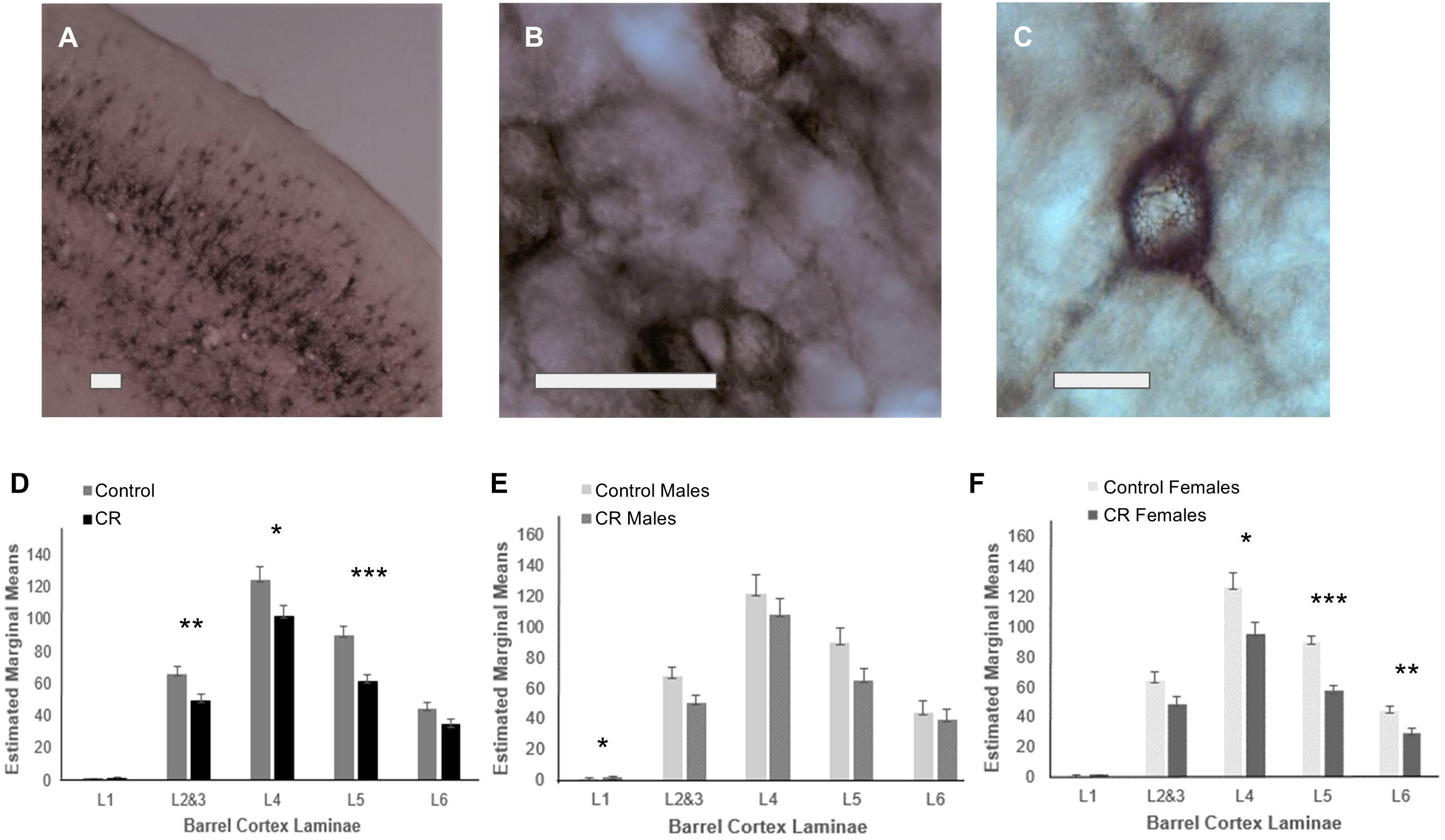
Prenatal caloric restriction results in a reduced density of PNNs in female CD-1 offspring. Changes in offspring PNN density correlated with the presence of maternal caloric restriction. (a) representative image of a control WFA-stained barrel cortex. Scale bar represents 100 μm. (b) representative image of layer 4 of a control WFA-stained barrel cortex at higher magnification. Scale bar represents 40 μm. (c) representative image of a WFA positive PNN in layer 4. Scale bar represents 25 μm. (d) in utero caloric restriction (*N* = 19) decreased the averaged quantity of PNNs in laminae 2 and 3, 4, 5, and 6 when quantified at P30 compared to controls (*N* = 13). (e) while restricted mice having fewer PNNs was still evident when divided by sex, the pattern shown by male CR (*N* = 10) and control (*N* = 7) animals did not reach significance in any layers. (f) the decrease in PNN density was far more pronounced in prenatally restricted female pups (*N* = 9) compared control (*N* = 6) female offspring. At P30, laminae 4, 5, and 6 in prenatally calorically restricted females displayed a lessened density of PNNs of at least *p* < 0.05. Bars represent population means. Error bars are set at a 95% confidence interval; * *p* < 0.05, ** *p* < 0.01, *** *p* < 0.001, **** *p* < 0.0001.

### 3.6 Offspring sex determined the impact of prenatal caloric restriction on perineuronal net density

Past studies have found that maternal diet has differing effects on male and female offspring [54, 55, 89], so sex-specific comparisons were also conducted. PNNs quantified as a function of laminae were compared by sex to assess any sexually dimorphic outcomes of pCR. Overall, pCR males (*M* = 53.62±22.52) displayed a 9.22% reduction in PNN density compared to control males (*M* = 64.52±17.58) (*F* (1,15) = 173.83, *p* < 0.0001). While pCR males also had a lower later-specific PNN density compared to control males for layers 2 and 3 (1B; *M* = 50.33±67.29 vs *M* = 67.29±6.74), 4 (1B; *M* = 107.7±10.97 vs *M* = 121.52±13.11), 5 (1B; *M* = 65.07±8.10 vs *M* = 89.67±9.69), and 6 (1B; *M* = 38.97±7.14 vs *M* = 43.43±8.54), none of these differences were statistically significant (Figure 5E).

Following the same pattern, pCR females (*M* = 46.10±12.42) displayed a 16.84% reduction in PNN density compared to control females (*M* = 64.77±13.03) (*F* (1,13) = 447.39, *p* < 0.0001). pCR females also displayed a layer-specific decrease in PNN density compared to control females for layers 2 and 3 (*M* = 48.56±5.36 vs *M* = 63.67±6.57), 4 (*M* = 94.74±8.52 vs *M*= 125.89±10.43), 5 (*M* = 56.96±4.01 vs *M* = 89.39±4.92), and 6 (*M* = 29.39±2.96 vs *M* = 44.00±3.63). Unlike in their male counterparts, the reduction in PNN density was significant for females in layers 4 (*F* (10,13) = 0.17, *p* < 0.05), 5 (*F* (10,13) = 1.75, *p* < 0.0001) and 6 (*F* (10,13) = 1.44, *p* < 0.01) (Figure 5F). Overall, the impact of prenatal caloric deprivation was more pronounced in the female group.

### 3.7 Prenatal caloric restriction increased the magnitude of sex differences in perineuronal net density

PNN density was also compared within the control and the pCR animals to gauge if there were differences in PNN expression between the sexes of each group. Control females (*M* = 64.76±13.03) had a greater density of PNNs compared to control males (*M* = 64.52±17.58), but this difference was not significant. This pattern proved to be layer-specific across layers 1 (*M* = 0.83±1.39), 4 (*M* = 125.89±30.49), 5 (*M* = 89.67±24.46), and 6 (*M* = 44.00±6.92) compared to control males of the same respective layers (Layer 1: *M* = 0.71±1.13; Layer 4: *M* = 121.52±30.63; Layer 5: *M* = 89.39±9.95; Layer 6: *M* = 43.43±17.40) (*F* (4,14) = 1.12, *p* > 0.05) (Supplemental Figure 6A).

In contrast, pCR females (*M* = 46.15±19.30) had an overall decreased PNN density compared to pCR males (*M* = 51.75±21.05), a difference that was statistically significant (*F* (1,17) = 188.11, *p* < 0.0001). To investigate whether this difference was layer-specific or global, we also compared the individual cortical layers. Prenatal CR females displayed a reduced PNN density across layers 1 (*M* = 1.11±1.18), 2 and 3 (*M* = 48.56±50.33), 4 (*M* = 94.74±21.90), 5 (*M* = 56.96±13.19), and 6 (*M* = 29.38±9.92) compared to the pCR males of the same respective layers (*M* = 1.67±2.36; *M* = 50.33±19.94; *M* = 107.70±31.13; *M* = 60.07±26.37; *M* = 38.97±25.46) (Supplemental Figure 6B). Significant effects were found in layers 1 (*F* (4,14) = 6.69, *p <* 0.05), 5 (*F* (4,14) = 11.28, *p <* 0.01) and 6 (*F* (4,14) = 8.70, *p <* 0.01) (Supplemental Figure 6B). Overall, our results show that the PNN densities of female mice were substantially more sensitive to pCR than they were in male mice.

### 3.8 Prenatal caloric restriction altered microglial cell morphology by increasing cell ramification

Unlike what had been observed for PNN distribution, Iba-1 staining revealed a uniform density of MGCs across all barrel cortex laminae (Figure 6; Supplemental Figure 5). Analysis of normalized luminance measurements generated no significance (*p* = 0.56) between the corpus callosum and cortical layers, further confirming that MGC density between layers remained consistent (Supplemental Figure 5) and that pCR did not impact overall MGC density. Following quantification of PNNs and MGCs, we analyzed MGC morphology through manual reconstructions with Neurolucida (Figure 6A-C). Staining for layer 1 in our experimental sample of tissue was too poor to reliably reconstruct cells, so that layer was excluded from our final analyses for all groups. Cellular morphology was analyzed on MGCs reconstructed in layers 2 - 6.

**Figure 6.**
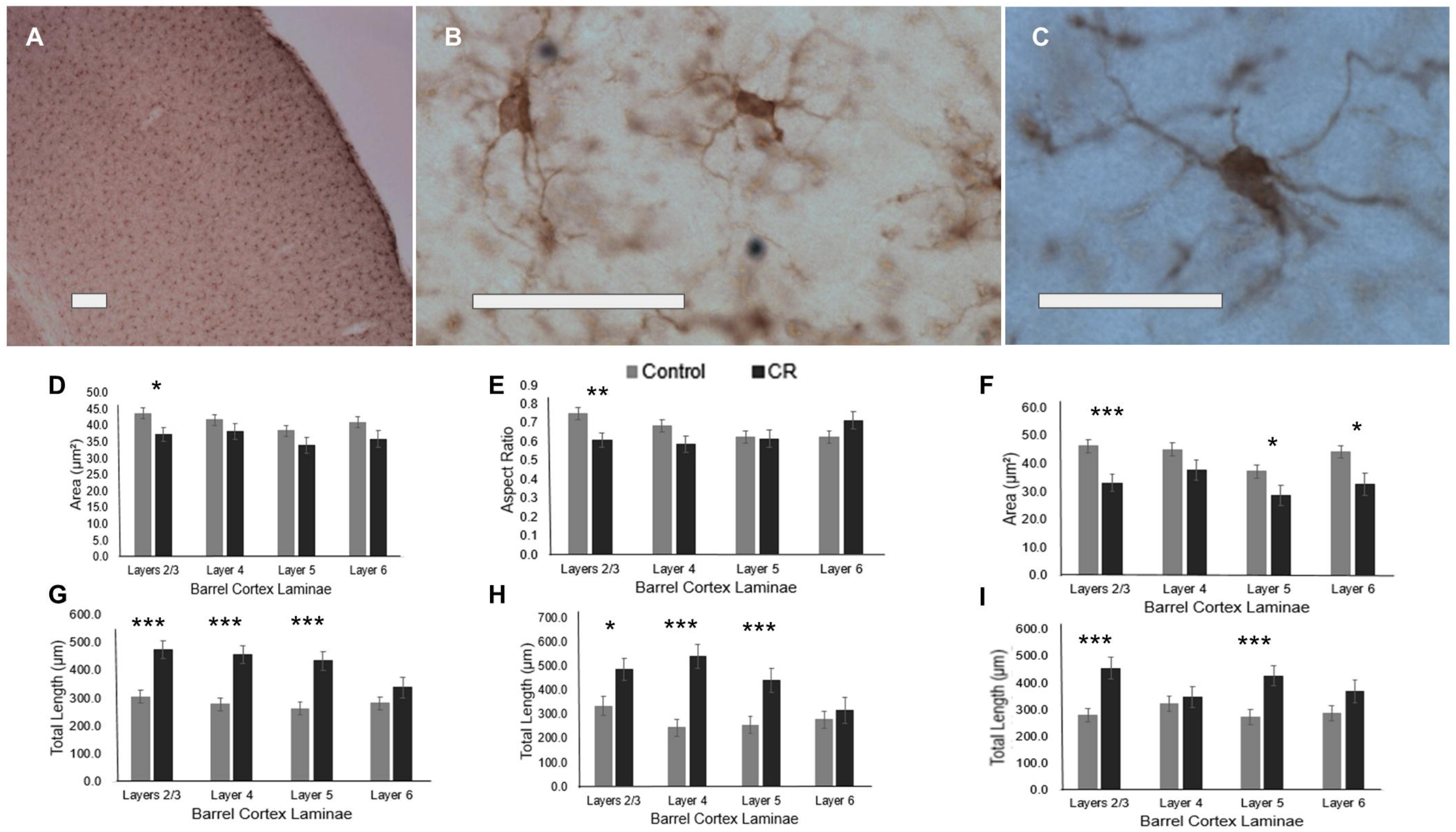
Prenatal caloric restriction results in increased ramification of microglia. (a) representative image of a Iba-1-stained barrel cortex. Scale bar represents 100 μm. (b) representative image of layer 4 of a Iba-1-stained barrel cortex revealing individual microglia. Scale bar represents 40 μm. (c) representative image of a Iba-1-stained microglia in layer 4. Scale bar represents 25 μm. All results were gathered from a total of 176 cells: 60 cells from prenatally restricted animals and 116 cells from control animals. (d) overall, there was a significant decrease in soma area for cells in layers 2 and 3 for restricted mice *(N* = 7) compared to control mice *(N* = 10). (e) prenatal caloric restriction of males (*N* = 4) decreased aspect ratio of soma compared to control males *(N* = 5). (f) prenatally restricted females (*N* = 3) had significantly smaller microglia soma area compared to control females *(N* = 5). (g) overall, prenatal caloric restriction significantly increased the total length of processes in layers 2 – 5. (h) prenatal caloric restriction of males significantly increased the total length of processes. (i) prenatal caloric restriction of females significantly increased the total length of micorglia processes. Bars represent population means. Error bars are set at a 95% confidence interval; * *p* < 0.05, ** *p* < 0.01, *** *p* < 0.001, **** *p* < 0.0001.

pCR induced an overall increased ramification of MGCs, evidenced by the lengthening of MGC processes and smaller MGC somata compared to controls (Figure 6). The effects of pCR on MGC morphology also varied as a function of laminae. Increased ramification brought on by pCR was most evident in layers 2 - 5 of the barrel field (Table 1, Figure 6). There was a less dramatic effect on MGC somata, and significance was most commonly obtained for cell perimeter, area, feret max, and feret min (Table 1, Figure 6). The lengthening of processes brought about by pCR was relatively consistent for all measured variables (Table 1, Figure 6).

### 3.9 Laminae-specific alterations in male microglia morphology were more generalized than in females

Similar to what we observed in our PNN analyses, we also found sex-specific differences between treatment groups. Both pCR males and females displayed more ramified MGCs versus their control counterparts. Males displayed significance throughout layers in a similar fashion to what was seen in the generalized analyses of both sexes (Table 2, Figure 6). This was especially characterized in restricted animals by decreased somata roundness and aspect ratio (Table 3, Figure 6E) and increased lengths of processes in layers 2 - 5 (Table 2, Figure 6H).

**Table 2.**
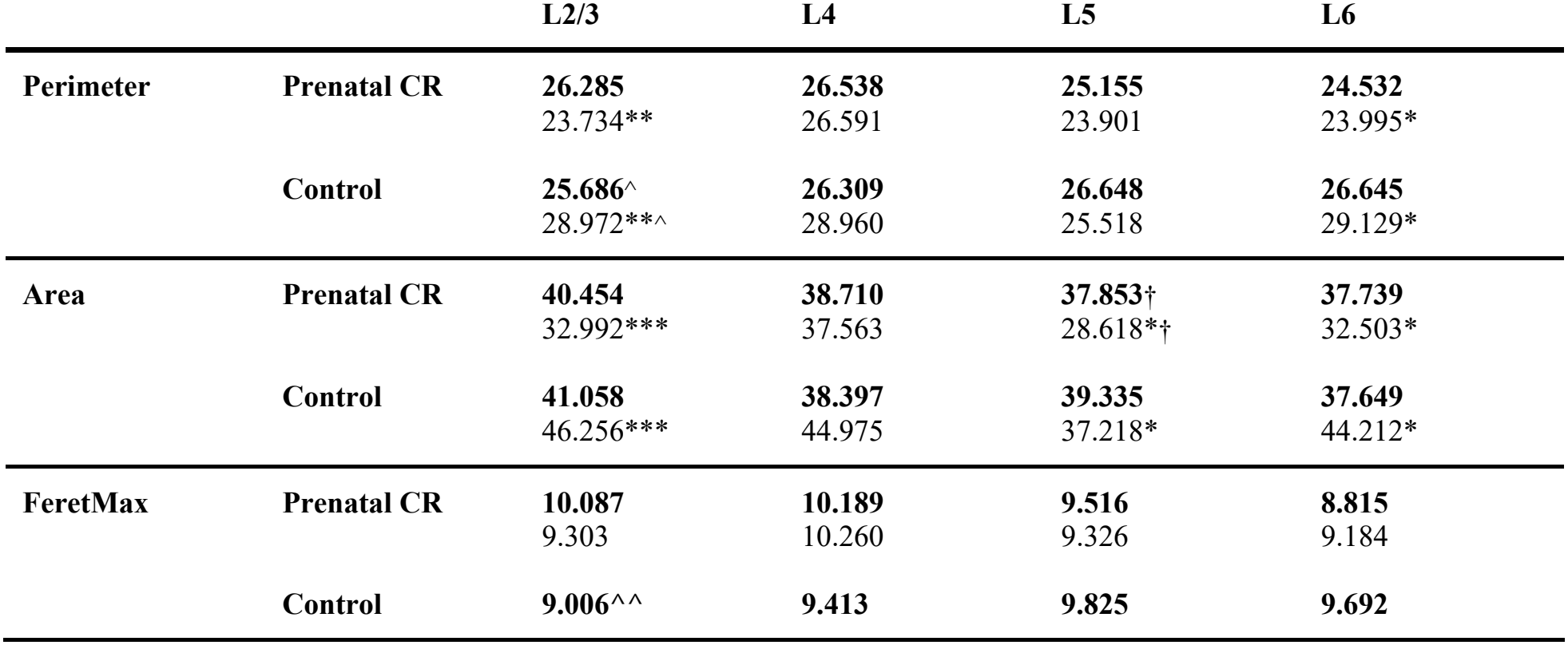
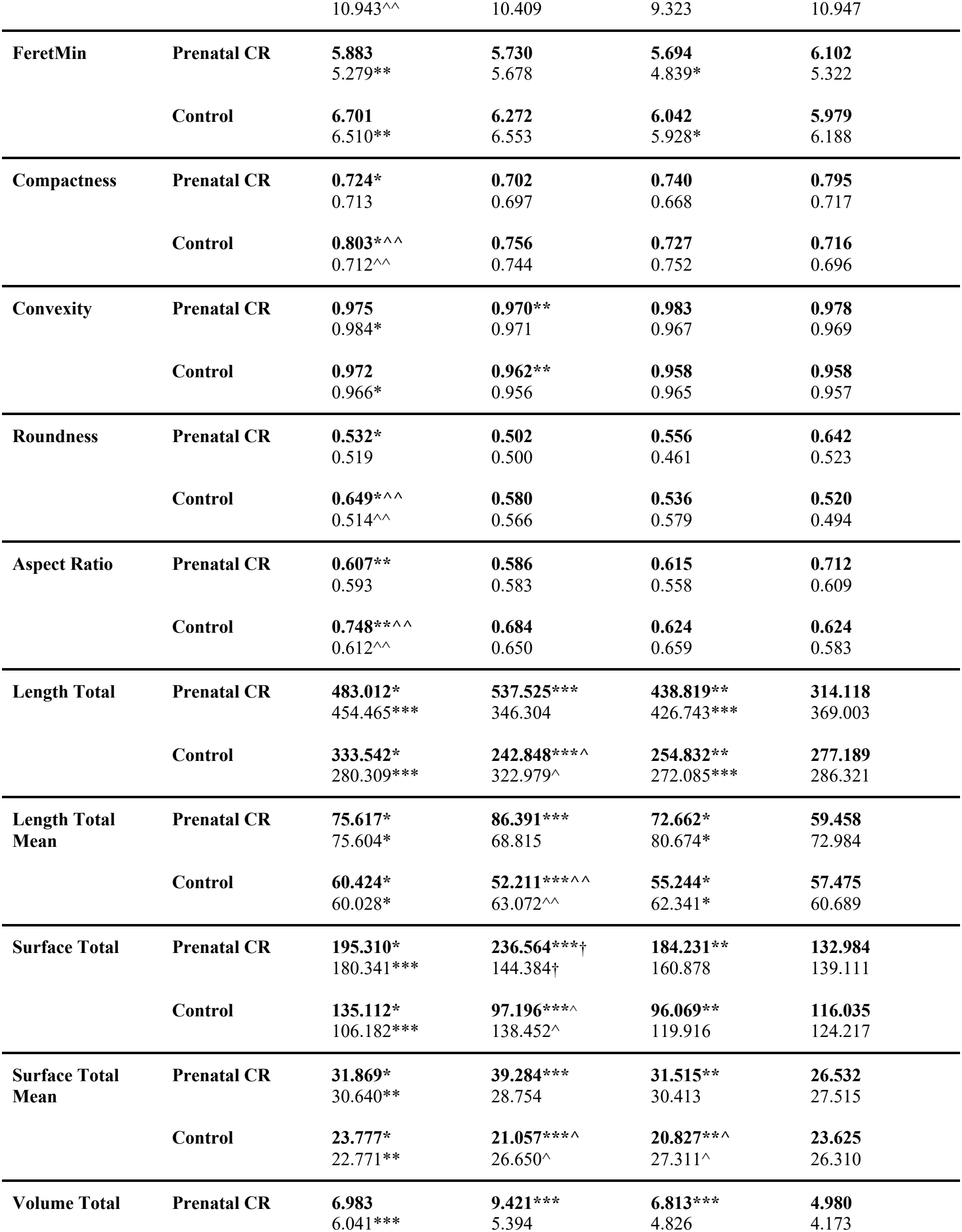
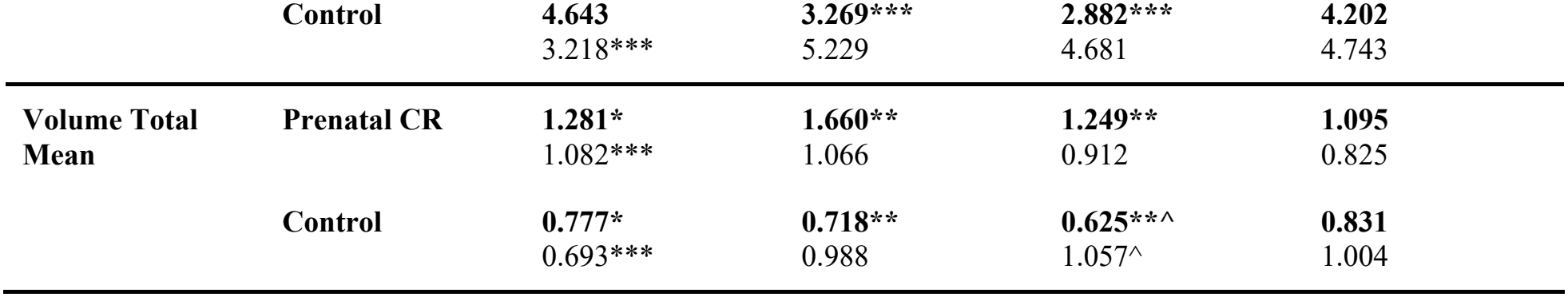
Microglial Morphometrics by Sex. Significance between male prenatal CR (*N* = 4) and male control (*N* = 5) animals is indicated by bolded values and * *p* < 0.05, ** *p* < 0.01, *** *p* < 0.001, **** *p* < 0.0001. Significance between female prenatal CR (*N* = 3) and female control (*N* = 5) animals is indicated by * *p* < 0.05, ** *p* < 0.01, *** *p* < 0.001, **** *p* < 0.0001. Significance between prenatal CR males (*N* = 4) and CR females (*N* = 3) is indicated by † *p* < 0.05, †† *p* < 0.01, ††† *p* < 0.001, †††† *p* < 0.0001. Significance between control males (*N* = 5) and control females (*N* = 5) is indicated by ^ *p* < 0.05, ^^ *p* < 0.01, ^^^ *p* < 0.001, ^^^^ *p* < 0.0001.

**Table 3.** Neuronal Soma Morphometrics. Significance between L4 and L6 in all animals (*N* = 13) is indicated by bolded values and * p < 0.05, ** p < 0.01, *** p < 0.001, **** p < 0.0001. Significance between male (*N* = 6) and female (*N* = 7) animals is indicated by bolded values and † p < 0.05, †† p < 0.01, ††† p < 0.001, †††† p < 0.0001. Significance between control (*N* = 6) and experimental (*N* = 7) animals is indicated by bolded values and ^ p < 0.05, ^^ p < 0.01, ^^^ p < 0.001, ^^^^ p < 0.0001.

|  |  |  | **L4** | **L6** |
|---|---|---|---|---|
| **Perimeter** | **Prenatal CR** | **Male** | 57.132 | 51.683 |
|  |  | **Female** | 54.290 | 60.758 |
|  | **Control** | **Male** | 60.585 | 59.700 |
|  |  | **Female** | 60.675 | 56.838 |
| **Area** | **Prenatal CR** | **Male** | 200.533 | 181.540 |
|  |  | **Female** | 188.239 | 232.028 |
|  | **Control** | **Male** | 231.530 | 200.098 |
|  |  | **Female** | 221.886 | 181.080 |
| **FeretMax** | **Prenatal CR** | **Male** | 20.168 | **17.917†** |
|  |  | **Female** | 19.220 | **22.592†** |
|  | **Control** | **Male** | 22.008 | 21.181 |
|  |  | **Female** | 23.281 | 18.694 |
| **FeretMin** | **Prenatal CR** | **Male** | 14.068 | 13.925 |
|  |  | **Female** | 14.095 | 14.617 |
|  | **Control** | **Male** | 14.363 | 13.656 |
|  |  | **Female** | 13.431 | 13.506 |
| **Compactness** | **Prenatal CR** | **Male** | **0.773\*** | **0.846\*†^** |
|  |  | **Female** | 0.810 | **0.771†** |
|  | **Control** | **Male** | 0.777 | **0.752^** |
|  |  | **Female** | 0.729 | 0.821 |
| **Convexity** | **Prenatal CR** | **Male** | 0.958 | 0.980 |
|  |  | **Female** | 0.974 | 0.976 |
|  | **Control** | **Male** | 0.971 | 0.956 |
|  |  | **Female** | 0.973 | 0.944 |
| **Roundness** | **Prenatal CR** | **Male** | **0.599\*** | **0.718\*†^** |
|  |  | **Female** | 0.661 | **0.601†** |
|  | **Control** | **Male** | 0.606 | **0.566^** |
|  |  | **Female** | 0.538 | 0.680 |
| **Aspect Ratio** | **Prenatal CR** | **Male** | 1.476 | 1.293 |
|  |  | **Female** | **1.370^^** | 1.552 |
|  | **Control** | **Male** | 1.533 | **1.560†** |
|  |  | **Female** | **1.748\*^^** | **1.385\*†** |

Significant differences in the female group were mostly found in layers 2 and 3 (Table 2, Figure 6). There was a more dramatic difference in the MGC somata of pCR females compared to males, with restricted female somata displaying a significantly decreased perimeter, area, feret min, and convexity compared to control somata (Table 2, Figure 6F). MGCs from restricted females also possessed increased process lengths compared to controls (Table 2, Figure 6I). These differences were most prominent in layers 2, 3, and 5 (Table 2).

### 3.10 Prenatal caloric restriction decreased the magnitude of sex differences in microglia

Our analysis also included a comparison of pCR males to pCR females and control males to control females. There were noticeable differences between control animals–MGCs from our control females tended to have larger, less rounded soma compared to control males, especially in cortical layers 2 and 3 (Table 2, Supplemental Figure 7). Control female processes were also typically longer than control male processes, these differences being most dramatic in layer 4 of the barrel cortex (Table 2, Supplemental Figure 8). Compared to restricted male offspring, pCR females typically had more ramified MGCs with smaller soma (Table 2, Supplemental Figure 7) and longer processes (Table 2, Supplemental Figure 8).

### 3.11 Prenatal caloric restriction altered neuronal somata

Considering the relation between PNNs and parvalbumin-positive interneurons [13], differences in barrel cortex neuronal morphology were also measured by utilizing Golgi-Cox-stained tissue (see methods, Figure 7). Neuronal morphology was quantified as a function of cortical laminae, though analysis was limited to layers 4 and 6 of the barrel cortex. Layer 4 has a central role in the early postnatal development of rodents. This layer contains a whisker-specific map, receiving thalamocortical signals which correspond to the sensory inputs of individual whiskers [10]. In relation, layer 6 corticothalamic neurons have been shown to receive afferent connections from the thalamus, allowing the cortex to process and relay sensory inputs [10]. pCR resulted in overwhelmingly larger, more rounded neuronal somata in barrel cortex layers 4 and 6. Analyses were run by treating excitatory and inhibitory cells as different groups.

**Figure 7.**
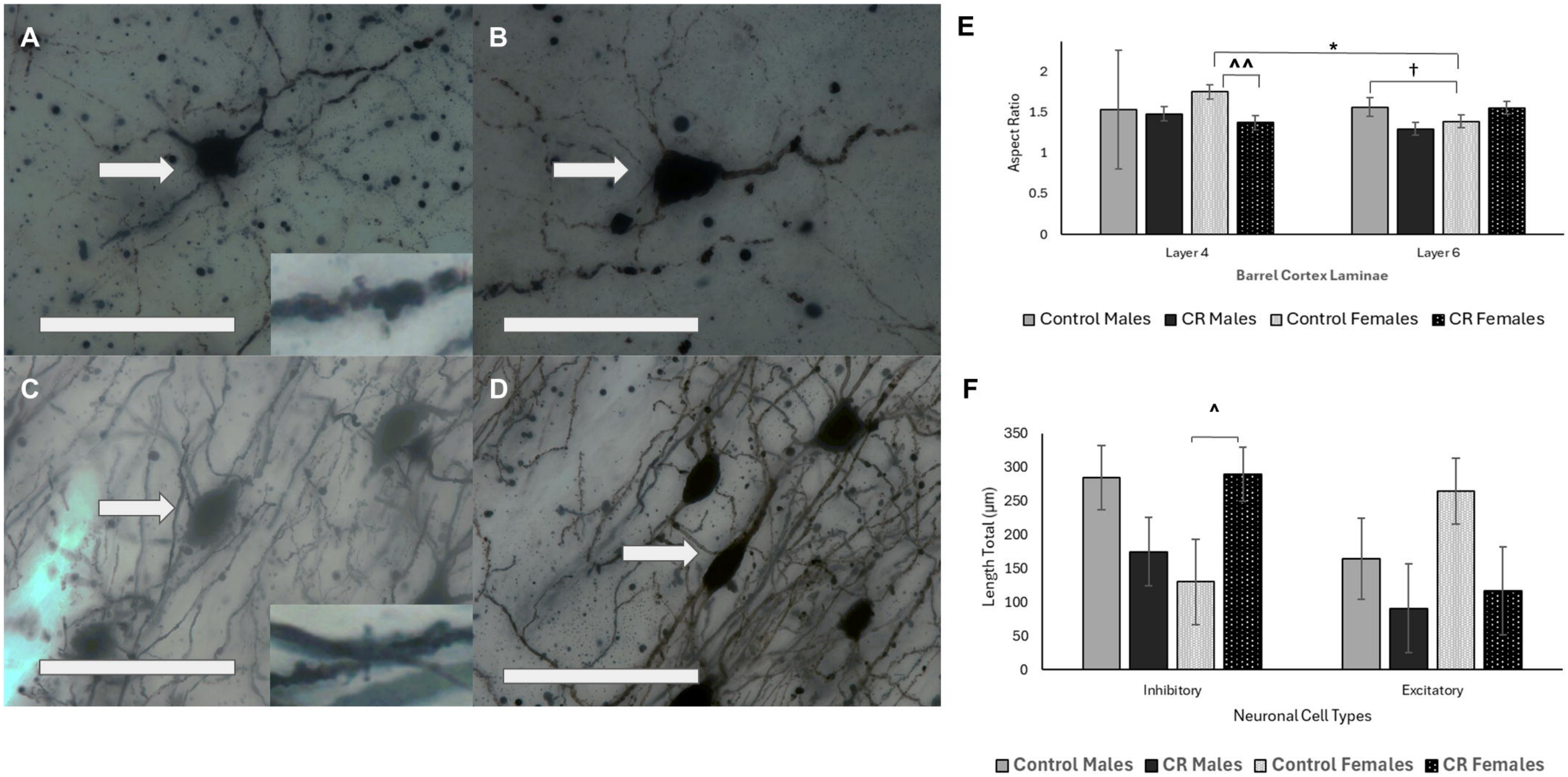
Prenatal caloric restriction altered neuronal morphology in both excitatory and inhibitory interneurons. (a) representative image of a CR animal’s excitatory neuron with a magnified image of dendritic spines, (b) a CR animal’s inhibitory neuron, (c) a control animal’s excitatory neuron with a magnified image of dendritic spines, and (d) a control animal’s inhibitory neuron. All images are of female animals in layer 4 of the barrel cortex. Scale bars represents 100 μm. Arrows indicate identified cells. (e) neuronal soma aspect ratio decreased in layer 4 and layer 6 of the barrel cortex in prenatal CR animals, though this decrease was only significant in female animals. (f) prenatal CR resulted in significantly increased dendritic length total for layer 4 in female animals. Bars represent population means. Significance between L4 and L6 in all animals (*N* = 13) is indicated by bolded values and * *p* < 0.05, ** *p* < 0.01, *** *p* < 0.001, **** *p* < 0.0001. Significance between male (*N* = 6) and female (*N* = 7) animals is indicated by bolded values and † *p* < 0.05, †† *p* < 0.01, ††† *p* < 0.001, †††† *p* < 0.0001. Significance between control (*N* = 6) and experimental (*N* = 7) animals is indicated by bolded values and ^ *p* < 0.05, ^^ *p* < 0.01, ^^^ *p* < 0.001, ^^^^ *p* < 0.0001. Bars represent population means. Error bars are set at a 95% confidence interval.

Analyzing somatic variables showed that the feret max of layer 6 pCR neurons significantly increased (F (1,59) = 6.79, *p* < 0.05) between male (*M* = 17.92±1.27) and female animals (*M* = 22.60±1.27) (Table 3).

Further analysis of the somatic variables showed that the aspect ratio significantly increased (F (1,59) = 7.02, *p* < 0.01) between pCR (*M* = 1.37±0.08) and control females (*M* = 1.74±0.11) in layer 4, increased (F (1,59) = 4.96, *p* < 0.05) between layer 6 (*M* = 1.39±0.12) and layer 4 (*M* = 1.75±0.12) in control females, and increased (F (1,59) = 5.71, *p* < 0.05) between control males (*M* = 1.56±0.12) and control females (*M* = 1.39±0.12) in layer 6 (Figure 7E) (Table 3).

Compactness was significantly higher (F (1,59) = 4.26, *p* < 0.05) in pCR males in layer 6 (*M* = 0.85±0.02) compared to layer 4 (*M* = 0.77±0.03), higher (F (1,59) = 5.11, *p* < 0.05) in pCR males (*M* = 0.85±0.02) compared to pCR females (*M* = 0.77±0.05) in layer 6, and higher (F (1,59) = 5.01, *p* < 0.05) in pCR males (*M* = 0.85±0.02) compared to control males (*M* = 0.75±0.04) in layer 6 (Table 3).

Soma roundness significantly increased (*F* (1,59) = 4.70, *p* < 0.05) in pCR males in layer 6 (*M* = 0.71±0.04) compared to layer 4 (*M* = 0.60±0.03), increased (*F* (1,59) = 5.22, *p* < 0.05) in pCR males (*M* = 0.71±0.04) compared to pCR females (*M* = 0.60±0.02) in layer 6, and increased (*F* (1,59) = 5.41, *p* < 0.05) in pCR males (*M* = 0.71±0.04) compared to control males (*M* = 0.57±0.06) in layer 6 (Table 3).

### 3.12 Prenatal caloric restriction changed dendritic morphology in excitatory and inhibitory neurons

After reconstructing neuronal dendritic morphology, a MANOVA revealed overall significance between treatment, cortical layer, sex, and cell type (*F* (7,287) = 7.61, *p* < 0.001). Significance was observed in dendritic length total, length total mean, volume total, and node total. The majority of the significant effects were driven by inhibitory neurons, the prevalence of which were evenly distributed across the treatment and control groups. Significance was also found in both layers 4 and 6 of the barrel cortex, both male and female animals, and in both inhibitory and excitatory neuronal cell types.

For inhibitory neurons, neuronal dendrites in pCR animals were overall longer than the dendrites of control animals. In contrast, excitatory neuronal dendrites in pCR animals were shorter than the dendrites of control animals. There were also layer-specific sex differences. Overall, the inhibitory neuronal dendrites of pCR males were longer than those of pCR females, though the excitatory dendrites of pCR males were shorter than those of pCR females. Similarly, the inhibitory dendrites of control males were also longer than the dendrites of control females, and the excitatory dendrites of control males were shorter than those of control females.

Dendritic length total was significantly increased (*F* (1,293) = 16.02, *p* < 0.001) in inhibitory neurons in pCR males in layer 6 (*M =* 608.74±95.83) compared to layer 4 (*M* = 174.81±50.71), increased (*F* (1,293) = 4.56, *p* < 0.05) in inhibitory neurons in pCR females in layer 4 (*M* = 289.59±39.60) compared to control females in layer 4 (*M* = 130.18±63.38) (Figure 7F), and increased (*F* (1,293) = 13.44, *p* < 0.001) in inhibitory neurons in pCR males in layer 6 (*M* = 608.74±95.83) compared to control males in layer 6 (*M* = 111.86±95.83) (Table 4).

**Table 4.** Neuronal Dendritic Morphometrics. Significance between L4 and L6 in all animals (*N* = 13) is indicated by bolded values and * p < 0.05, ** p < 0.01, *** p < 0.001, **** p < 0.0001. Significance between male (*N* = 6) and female (*N* = 7) animals is indicated by bolded values and † p < 0.05, †† p < 0.01, ††† p < 0.001, †††† p < 0.0001. Significance between control (*N* = 6) and experimental (*N* = 7) animals is indicated by bolded values and ^ p < 0.05, ^^ p < 0.01, ^^^ p < 0.001, ^^^^ p < 0.0001.

|  |  |  |  | **L4** | **L6** |
|---|---|---|---|---|---|
| **Length Total** | **Prenatal CR** | **Inhibitory** | **Male** | **174.816\*\*\*** | **608.743\*\*\*^^^** |
|  |  |  | **Female** | **289.590^** | 384.844 |
|  |  | **Excitatory** | **Male** | 91.007 | 197.520 |
|  |  |  | **Female** | 117.007 | 298.957 |
|  | **Control** | **Inhibitory** | **Male** | 284.586 | **111.857^^^** |
|  |  |  | **Female** | **130.175^** | 237.760 |
|  |  | **Excitatory** | **Male** | 164.239 | 261.632 |
|  |  |  | **Female** | 264.104 | 258.500 |
| **Length Total Mean** | **Prenatal CR** | **Inhibitory** | **Male** | **17.028\*\*\*** | **36.086^\*\*\*††** |
|  |  |  | **Female** | **13.507\*\*** | **22.906\*\*††** |
|  |  | **Excitatory** | **Male** | **7.367†^^^** | 9.510 |
|  |  |  | **Female** | **16.260†** | 14.914 |
|  | **Control** | **Inhibitory** | **Male** | **21.521†††** | **23.000^** |
|  |  |  | **Female** | **8.713\*\*\*†††** | **28.760\*\*\*** |
|  |  | **Excitatory** | **Male** | **20.683^^^** | 15.187 |
|  |  |  | **Female** | 22.426 | 17.873 |
| **Volume Total** | **Prenatal CR** | **Inhibitory** | **Male** | 28.017 | 7.189 |
|  |  |  | **Female** | 36.762 | 4.545 |
|  |  | **Excitatory** | **Male** | 19.087 | **44.098†††** |
|  |  |  | **Female** | **17.850\*\*\*** | **309.028\*\*\*†††^^** |
|  | **Control** | **Inhibitory** | **Male** | **113.593†** | 57.900 |
|  |  |  | **Female** | **1.537†** | 2.808 |
|  |  | **Excitatory** | **Male** | 32.183 | 71.467 |
|  |  |  | **Female** | 21.669 | **3.053^^** |
| **Node Total** | **Prenatal CR** | **Inhibitory** | **Male** | **4.440†††** | **9.143^** |
|  |  |  | **Female** | **11.293\*†††^^** | **7.750\*** |
|  |  | **Excitatory** | **Male** | 5.800 | 8.350 |
|  |  |  | **Female** | **2.933\*** | **8.714\*** |
|  | **Control** | **Inhibitory** | **Male** | 5.286 | **2.286^** |
|  |  |  | **Female** | **6.562^^** | 3.000 |
|  |  | **Excitatory** | **Male** | **3.167\*** | **7.050\*** |
|  |  |  | **Female** | 4.852 | 7.136 |

Dendritic length total mean was increased (*F* (1,293) = 17.27, *p* < 0.001) in inhibitory neurons in pCR males in layer 6 (*M =* 36.09±4.05) compared to layer 4 (*M* = 17.02±2.15), increased (*F* (1,293) = 8.84, *p* < 0.01) in inhibitory neurons in pCR females in layer 6 (*M* = 22.91±2.68) compared to pCR females in layer 4 (*M* = 13.51±1.68), increased (*F* (1,293) = 7.35, *p* < 0.01) in inhibitory neurons in pCR males in layer 6 (*M* = 36.09±4.05) compared to pCR females in layer 6 (*M* = 22.91±2.68), increased (*F* (1,293) = 5.16, *p* < 0.05) in excitatory neurons in pCR females in layer 4 (*M* = 16.26±2.77) compared to pCR males in layer 4 (*M* = 7.37±2.77), increased (*F* (1,293) = 14.52, *p* < 0.001) in inhibitory neurons in control males in layer 4 (*M* = 21.52±2.03) compared to control females in layer 4 (*M* = 8.71±2.68), increased (*F* (1,293) = 13.31, *p* < 0.001) in inhibitory neurons in control females in layer 6 (*M* = 28.76±4.80) compared to control females in layer 4 (*M* = 8.71±2.68), increased (*F* (1,293) = 12.61, *p* < 0.001) in excitatory neurons in control males in layer 4 (*M* = 20.68±2.53) compared to pCR males in layer 4 (*M* = 7.37±2.77), and increased (*F* (1,293) = 5.21, *p* < 0.05) in inhibitory neurons in pCR males in layer 6 (*M* = 36.09±4.05) compared to control males in layer 6 (*M* = 23.00±4.05) (Table 4).

Dendritic volume total was significantly increased (*F* (1,293) = 12.94, *p* < 0.001) in excitatory neurons in pCR females in layer 6 (*M* = 309.03±66.85) compared to layer 4 (*M* = 17.85±45.67), increased (*F*(1,293) = 11.64, *p* < 0.001) in excitatory neurons in pCR females in layer 6 (*M* = 309.03±66.85) compared to pCR males in layer 6 (*M* = 44.10±39.55), increased (*F* (1,293) = 4.09, *p* < 0.05) in inhibitory neurons in control males in layer 4 (*M* = 113.60±33.42) compared to control females in layer 4 (*M* = 1.54±44.22), and increased (*F* (1,293) = 15.89, *p* < 0.01) in excitatory neurons in pCR females in layer 6 (*M* = 309.03±66.85) compared to control females in layer 6 (*M* = 3.05±37.71) (Table 4).

Dendritic node total was significantly increased (*F* (1,293) = 5.35, *p* < 0.05) in inhibitory neurons in pCR females in layer 4 (*M =* 11.29±0.92) compared to layer 6 (*M* = 7.75±1.48), increased (*F* (1,293) = 20.84, *p* < 0.001) in inhibitory neurons in pCR females in layer 4 (*M* = 11.29±0.92) compared to pCR males in layer 4 (*M* = 4.44±1.18), increased (*F* (1,293) = 4.56, *p* < 0.05) in excitatory neurons in pCR females in layer 6 (*M* = 8.71±2.24) compared to pCR females in layer 4 (*M* = 2.93±1.53), increased (*F* (1,293) = 3.46, *p* < 0.05) in excitatory neurons in control males in layer 6 (*M* = 7.05±0.94) compared to control males in layer 4 (*M* = 3.17±1.39), increased (*F* (1,293) = 7.36, *p* < 0.01) in inhibitory neurons in pCR females in layer 4 (*M* = 11.29±0.92) compared to control females in layer 4 (*M* = 6.56±1.48), and increased (*F* (1,293) = 4.70, *p* < 0.05) in inhibitory neurons in pCR males (*M* = 9.14±2.24) compared to inhibitory neurons in control males in layer 6 (*M* = 2.29±1.50) (Table 4).

### 3.13 Summary

Overall, pCR offspring displayed reduced exploratory behavior, spending significantly more time in the outer arena than control mice during the open-field test. pCR mice also moved slower and less compared to control mice. pCR significantly lowered PNN density across all cortical layers compared to control mice. There were also layer-specific reductions in PNN densities in pCR male and female mice compared to control males and females. pCR also resulted in increased microglial ramification compared to the control group. Consistent with these glial changes, neurons in pCR mice displayed overall rounder somata. Dendritic lengths also noticeably differed between inhibitory and excitatory neurons across treatment conditions in a cell-type-specific manner.

## 4. DISCUSSION

Utilizing a mouse model, we have demonstrated that pCR results in behavioral, neuronal, and glial alterations. Specifically, we have demonstrated that pups of calorically restricted dams moved less and displayed more anxiety-related behaviors. These behavioral changes were correlated with a lower density of PNNs and increased ramification of microglia, both of which were more prominent in female animals. Similarly, neurons showed overall smaller somata following pCR. Taken together, these results show that restricted prenatal caloric intake alters the development of neuronal and non-neuronal cells in the perinatal brain, a restructuring with long-lasting effects that may contribute to persistent changes in postnatal brain function and behavior.

### 4.1 The impact of prenatal caloric restriction on open-field behavior

In the open-field tests, control male animals spent more time in the outer arena compared to their female counterparts. In contrast, control females displayed increased activity and ambulation compared to control males, all of which is consistent with previous reports [27, 68].

Offspring exposed to pCR displayed higher levels of anxiety with both restricted males and females spending significantly more time in the outer arena, and pCR female mice in particular displayed decreased ambulatory activity versus controls [2, 40, 46, 66]. Restricted diets in utero have been shown to affect rodent performance on behavioral tasks, the effects of which are present even with sufficient postnatal nutrition [2, 30]. As observed in our study, pCR animals of both sexes displayed altered performance on the open-field task, spending more time in the outer arena compared to controls [2, 46, 66]. Our results further support previous findings, demonstrating the postnatal behavioral effects of pCR.

### 4.2 Neuroanatomical analyses

There were layer and sex-specific decreases in PNN density due to pCR, with layers 4 - 6 of the barrel field and female mice being the most affected. Similarly, MGC were impacted, with pCR increasing layer and female-specific ramification of MGCs in the barrel cortex. Our neuronal data demonstrated the effects of pCR on neuronal soma size, as restricted mice had overall smaller somata. This complements the impact of whisker trimming, a form of rodent sensory deprivation, which leads to decreases of the soma area in non-pyramidal cells [20].

PNN attenuation after pCR is noteworthy, especially considering the nets first appear around cortical neurons around the closure of the developmental critical period. Early stress itself induces neurocytological and functional changes in the mouse barrel cortex, including dendritic spine loss, reduced activity of PV+ interneurons, and enhanced activity of excitatory neurons [19]. PNN degradation in various brain regions has been shown to impair cognitive function in terms of object recognition [62] and ability to consolidate memories [71]. In contrast, increasing PNN expression enhances memory recall [71]. As PNNs partially function to suppress the firing of PV-positive interneurons [13, 14, 71], they mediate the role these neurons play in the maturation of cortical circuits. Given this, it would be reasonable to hypothesize that a decrease in PNN density may also be accompanied by cognitive impairment, as a lower PNN density would be associated with less synaptic stability.

Our study’s findings that pCR also resulted in hyper-ramified MGC phenotypes may be in line with past studies. Mature MGCs themselves actively self-renew and maintain the health of the CNS by aiding in the removal of cellular debris, something they signal for by switching between ramified and activated phenotypes [7]. The increased ramification we found in prenatally restricted MGCs may impact the functions of these macrophages by affecting their ability to detect CNS insults.

Despite the typical ameboid-ramified cycle healthy self-renewing MGCs display, aged MGCs have a diminished capacity to carry out these standard functions [34]. P30 was the only age at which we examined the effects of our pCR diet on resulting offspring, finding the cells in a state which suggested that they were detecting less inflammation in the barrel cortex. Considering the tendency of MGCs to take on a more senescent phenotype with age [4], future studies may wish to examine the effects of pCR on MGCs in older animals.

While the effects of pCR were more dramatic in females, hyper-ramified MGCs extended across more layers of the cortex in our restricted males compared to restricted females. One explanation for this may be the speed at which MGCs aged in our two sexes and further sexual dimorphism of MGCs [58]. The neuroprotective factors of estrogen, which may underlie sex differences in MGC phenotypes, have been demonstrated in numerous studies with emphasis on this hormone’s anti-inflammatory effects [50, 81, 84]. Sexual differentiation of MGC responses have been observed in both healthy brains and in cases of neurodegeneration, though female MGCs typically display inflammatory phenotypes in both cases [1, 56]. Models of cortical injury further emphasize this, considering lesion sites in female brains are dominated by much more ameboid, activated MGCs compared to male lesion sites [1]. The pCR manipulation done in this study had a sexually dimorphic impact on MGCs which corresponds with this past research. Different neuroinflammatory responses between males and females provide some logical explanation for the sex differences in MGC phenotype we found.

### 4.3 Limitations

Given restrictions during the COVID-19 pandemic, there were noticeable confounds in animal ages between treatment and control groups in our behavioral experiments. Testing sessions were abruptly paused, resulting in delays when recording cohort data. As mentioned in our methods section, behavioral animal ages ranged from 42 to 387 postnatal days because of this. However, overall variation of behavior within this population was relatively small, mitigating the concern. A separate study in which we compared the behavior of young and old animals in an Open-Field test also produced no significant differences [49]. Nevertheless, this age gap is still a stark contrast to our single histology timepoint, P30, which is the long-established standard for our lab and was chosen for comparison.

### 4.4 Summary

Maternal caloric restriction before and throughout gestation, even when immediately followed by an *ad libitum* postnatal diet, impacted the behavior and neurocytology of resulting offspring in this study. Our data complements existing literature on the developmental effects of prenatal diet, highlighting the consequences of restricted caloric intake in utero.

## References

[1] Acaz-Fonseca, E., Duran, J. C., Carrero, P., Garcia-Segura, L. M., & Arevalo, M. A. (2015). Sex differences in glia reactivity after cortical brain injury: Sex differences in reactive gliosis. Glia, 63(11), 1966–1981. 10.1002/glia.22867

[2] Akitake, Y., Katsuragi, S., Hosokawa, M., Mishima, K., Ikeda, T., Miyazato, M., & Hosoda, H. (2015). Moderate maternal food restriction in mice impairs physical growth, behavior, and neurodevelopment of offspring. Nutrition Research, 35(1), 76–87. 10.1016/j.nutres.2014.10.014

[3] Allen Institute for Brain Science (2004). Allen Mouse Brain Atlas [Reference Atlas, Coronal Atlas]. Available from <u>mouse.brain-map.org.</u> Allen Institute for Brain Science (2011).

[4] Angelova, D. M., & Brown, D. R. (2019). Microglia and the aging brain: Are senescent microglia the key to neurodegeneration? Journal of Neurochemistry, 151(6), 676–688. 10.1111/jnc.14860

[5] Badimon, A., Strasburger, H. J., Ayata, P., Chen, X., Nair, A., Ikegami, A., Hwang, P., Chan, A. T., Graves, S. M., Uweru, J. O., Ledderose, C., Kutlu, M. G., Wheeler, M. A., Kahan, A., Ishikawa, M., Wang, Y.-C., Loh, Y.-H. E., Jiang, J. X., Surmeier, D. J., Schaefer, A. (2020). Negative feedback control of neuronal activity by Microglia. Nature, 586(7829), 417–423. 10.1038/s41586-020-2777-8

[6] Banning, C. (1946), Food Shortage and Public Health, First Half of 1945, Annals of the American Academy of Political and Social Science, 245 (The Netherlands during German Occupation (May 1946)). 93–110, doi:10.1177/000271624624500114, JSTOR 1024809, S2CID 145169282

[7] Bennett, M. L., & Bennett, F. C. (2020;2019). The influence of environment and origin on brain resident macrophages and implications for therapy. Nature Neuroscience, 23(2), 157–166. 10.1038/s41593-019-0545-6

[8] Besson, A. A., Lagisz, M., Senior, A. M., Hector, K. L., & Nakagawa, S. (2015). Effect of maternal diet on offspring coping styles in rodents: A systematic review and meta-analysis. Biological Reviews, 91(4), 1065–1080. 10.1111/brv.12210

[9] Bok, E., Jo, M., Lee, S., Lee, B.-R., Kim, J., & Kim, H.-J. (2019). Dietary restriction and neuroinflammation: A potential mechanistic link. International Journal of Molecular Sciences, 20(3), 464. 10.3390/ijms20030464

[10] Bosman, L. W., Houweling, A. R., Owens, C. B., Tanke, N., Shevchouk, O. T., Rahmati, N., Teunissen, W. H., Ju, C., Gong, W., Koekkoek, S. K., & De Zeeuw, C. I. (2011). Anatomical pathways involved in generating and sensing rhythmic whisker movements. Frontiers in Integrative Neuroscience, 5. 10.3389/fnint.2011.00053

[11] Cabungcal, J.-H., Steullet, P., Morishita, H., Kraftsik, R., Cuenod, M., Hensch, T. K., & Do, K. Q. (2013). Perineuronal Nets protect fast-spiking interneurons against oxidative stress. Proceedings of the National Academy of Sciences, 110(22), 9130–9135. 10.1073/pnas.1300454110

[12] Calkins, K., & Devaskar, S.U. (2011). Fetal origins of adult disease. Curr Probl Pediatr Adolesc Health Care. 41(6):158–76. doi: 10.1016/j.cppeds.2011.01.001. PMID: 21684471; PMCID: PMC4608552

[13] Carceller, H., Guirado, R., Ripolles-Campos, E., Teruel-Marti, V., & Nacher, J. (2020). Perineuronal nets regulate the inhibitory perisomatic input onto parvalbumin interneurons and γ activity in the prefrontal cortex. The Journal of Neuroscience, 40(26), 5008–5018. 10.1523/JNEUROSCI.0291-20.2020

[14] Carstens, K. E., Phillips, M. L., Pozzo-Miller, L., Weinberg, R. J., & Dudek, S. M. (2016). Perineuronal nets suppress plasticity of excitatory synapses on CA2 pyramidal neurons. The Journal of Neuroscience, 36(23), 6312–6320. 10.1523/JNEUROSCI.0245-16.2016

[15] Castro-Chavira, S. A., Aguilar-Vázquez, A. R., Martínez-Chávez, Y., Palma, L., Padilla-Gómez, E., & Diaz-Cintra, S. (2015). Effects of chronic malnourishment and aging on the ultrastructure of pyramidal cells of the dorsal hippocampus. Nutritional Neuroscience, 19(8), 329–336. 10.1179/1476830515y.0000000009

[16] Chang, Y.-M., Galler, J. R., & Luebke, J. I. (2003). Prenatal protein malnutrition results in increased frequency of miniature inhibitory postsynaptic currents in rat CA3 interneurons. Nutritional Neuroscience, 6(4), 263–267. 10.1080/1028415031000151549

[17] Cheetham, C. E., & Fox, K. (2011). The role of sensory experience in presynaptic development is cortical area specific. The Journal of Physiology, 589(23), 5691–5699. 10.1113/jphysiol.2011.218347

[18] Chen, C., Abrams, S., Pinhas, A., & Brumberg, J. C. (2008). Morphological heterogeneity of layer VI neurons in mouse barrel cortex. Journal of Comparative Neurology, 512(6), 726–746. 10.1002/cne.21926

[19] Chen, C.-C., & Brumberg, J. C. (2021). Sensory experience as a regulator of structural plasticity in the developing whisker-to-barrel system. Frontiers in Cellular Neuroscience, 15:770453. 10.3389/fncel.2021.770453. eCollection 2021. PMID: 35002626

[20] Chen, C.-C., Tam, D., & Brumberg, J. C. (2011). Sensory deprivation differentially impacts the dendritic development of pyramidal versus non-pyramidal neurons in layer 6 of mouse barrel cortex. Brain Structure and Function, 217(2), 435–446. 10.1007/s00429-011-0342-9

[21] Davis, J. A., Paul, J. R., McMeekin, L. J., Nason, S. R., Antipenko, J. P., Yates, S. D., Cowell, R. M., Habegger, K. M., & Gamble, K. L. (2020). High-fat and high-sucrose diets impair time-of-day differences in spatial working memory of male mice. Obesity, 28(12), 2347–2356. 10.1002/oby.22983

[22] Deal, A. W., Seshie, O., Lenzo, A., Cooper, N., Ozimek, N., & Solberg Woods, L. C. (2020). High-fat diet negatively impacts both metabolic and behavioral health in outbred heterogeneous stock rats. Physiological Genomics, 52(9), 379–390. 10.1152/physiolgenomics.00018.2020

[23] de Winter, F., Kwok, J. C., Fawcett, J. W., Vo, T. T., Carulli, D., & Verhaagen, J. (2016). The chemorepulsive protein Semaphorin 3A and perineuronal net-mediated plasticity. Neural Plasticity, 2016, 1–14. 10.1155/2016/3679545

[24] de Zwarte, Ingrid. (2020). The Hunger Winter. Cambridge: Cambridge University Press. p. 44. ISBN 9781108836807

[25] Dingess, P. M., Harkness, J. H., Slaker, M., Zhang, Z., Wulff, S. S., Sorg, B. A., & Brown, T. E. (2018). Consumption of a high-fat diet alters perineuronal nets in the prefrontal cortex. Neural Plasticity, 2018, 1–8. 10.1155/2018/2108373

[26] Dingess, P. M., Zhang, Z., Sorg, B. A., Ferrario, C. R., & Brown, T. E. (2020). Sex and region-specific effects of high fat diet on PNNS in obesity susceptible rats. Physiology & Behavior, 222, 112963. 10.1016/j.physbeh.2020.112963

[27] Elliott, B., & Grunberg, N. (2005). Effects of social and physical enrichment on open field activity differ in male and female Sprague–Dawley Rats. Behavioural Brain Research, 165(2), 187–196. 10.1016/j.bbr.2005.06.025

[28] Filiano, A. J., Gadani, S. P., & Kipnis, J. (2015). Interactions of innate and adaptive immunity in brain development and function. Brain Research, 1617, 18–27. 10.1016/j.brainres.2014.07.050

[29] Florian, M. L., & Nunes, M. L. (2011). Effects of intra-uterine and early extra-uterine malnutrition on seizure threshold and hippocampal morphometry of pup rats. Nutritional Neuroscience, 14(4), 151–158. 10.1179/147683010x12611460764804

[30] Gould, J. M., Smith, P. J., Airey, C. J., Mort, E. J., Airey, L. E., Warricker, F. D., Pearson-Farr, J. E., Weston, E. C., Gould, P. J., Semmence, O. G., Restall, K. L., Watts, J. A., McHugh, P. C., Smith, S. J., Dewing, J. M., Fleming, T. P., & Willaime-Morawek, S. (2018). Mouse maternal protein restriction during preimplantation alone permanently alters brain neuron proportion and adult short-term memory. Proceedings of the National Academy of Sciences, 115(31). 10.1073/pnas.1721876115

[31] Gutiérrez-Ospina, G., Manjarrez-Gutiérrez, G., González, C., López, S., Herrera, R., Medina Aguirre, I., & Hernández R J. (2002). Neither increased nor decreased availability of cortical serotonin (5HT) disturbs barrel field formation in isocaloric undernourished rat pups. International Journal of Developmental Neuroscience, 20(6), 497–501. 10.1016/s0736-5748(02)00058-8

[32] Gyoneva, S., Orr, A. G., & Traynelis, S. F. (2009). Differential Regulation of microglial motility by ATP/ADP and adenosine. Parkinsonism & Related Disorders, 15. 10.1016/s1353-8020(09)70813-2

[33] Hambidge, K.M., Krebs, N.F., Westcott, J.E., Garces, A., Goudar, S.S., Kodkany, B.S., Pasha, O., Tshefu, A., Bose, C.L., Figueroa, L., Goldenberg, R.L., Derman, R.J., Friedman, J.E., Frank, D.N., McClure, E.M., Stolka, K., Das, A., Koso-Thomas, M., Sundberg, S. (2014). Preconception Trial Group. Preconception maternal nutrition: a multi-site randomized controlled trial. BMC Pregnancy Childbirth, 14:111. doi: 10.1186/1471-2393-14-111. PMID: 24650219; PMCID: PMC4000057

[34] Harry, G. J. (2013). Microglia during development and aging. Pharmacology & Therapeutics (Oxford), 139(3), 313–326. 10.1016/j.pharmthera.2013.04.013

[35] Hatanaka, Y., Wada, K., & Kabuta, T. (2016). Maternal high-fat diet leads to persistent synaptic instability in mouse offspring via oxidative stress during lactation. Neurochemistry International, 97, 99–108. 10.1016/j.neuint.2016.03.008

[36] Heijmans, B. T., Tobi, E. W., Stein, A. D., Putter, H., Blauw, G. J., Susser, E. S., Slagboom, P. E., & Lumey, L. H. (2008). Persistent epigenetic differences associated with prenatal exposure to famine in humans. Proceedings of the National Academy of Sciences, 105(44), 17046–17049. 10.1073/pnas.0806560105

[37] Hellwig, S., Brioschi, S., Dieni, S., Frings, L., Masuch, A., Blank, T., & Biber, K. (2016). Altered microglia morphology and higher resilience to stress-induced depression-like behavior in CX3CR1-deficient mice. Brain, Behavior, and Immunity, 55, 126–137. 10.1016/j.bbi.2015.11.008

[38] Hockfield, S., Kalb, R. G., Zaremba, S., & Fryer, H. (1990). Expression of neural proteoglycans correlates with the acquisition of mature neuronal properties in the Mammalian Brain. Cold Spring Harbor Symposia on Quantitative Biology, 55, 505–514. 10.1101/sqb.1990.055.01.049

[39] Hoek, H. W., Brown, A. S., & Susser, E. (1998). The Dutch famine and schizophrenia spectrum disorders. Social Psychiatry and Psychiatric Epidemiology, 33(8), 373–379. 10.1007/s001270050068

[40] Jaiswal, A. K., Upadhyay, S. N., Satyan, K. S., & Bhattacharya, S. K. (1996). Behavioural effects of prenatal and postnatal undernutrition in rats. Indian Journal of Experimental Biology, 34, 1216–1219. PMID: 9246914.

[41] Janthakhin, Y., Rincel, M., Costa, A.-M., Darnaudéry, M., & Ferreira, G. (2017). Maternal high-fat diet leads to hippocampal and amygdala dendritic remodeling in adult male offspring. Psychoneuroendocrinology, 83, 49–57. 10.1016/j.psyneuen.2017.05.003

[42] Kang, S. S., Kurti, A., Fair, D. A., & Fryer, J. D. (2014). Dietary intervention rescues maternal obesity induced behavior deficits and neuroinflammation in offspring. Journal of Neuroinflammation, 11(1). 10.1186/s12974-014-0156-9

[43] Koss, K., Churchward, M. A., Tsui, C., & Todd, K. G. (2019). In vitro priming and hyper-activation of brain microglia: An assessment of phenotypes. Molecular Neurobiology, 56(9), 6409–6425. doi:10.1007/s12035-019-1529-y

[44] Lagisz, M., Blair, H., Kenyon, P., Uller, T., Raubenheimer, D., & Nakagawa, S. (2014). Transgenerational effects of caloric restriction on appetite: A meta-analysis. Obesity Reviews, 15(4), 294–309. 10.1111/obr.12138

[45] Leroy, T., Stroobants, S., Aerts, J.-M., D’Hooge, R., & Berckmans, D. (2009). Automatic analysis of altered gait in arylsulphatase A-deficient mice in the open field. Behavior Research Methods, 41(3), 787–794. 10.3758/brm.41.3.787

[46] Levay, E. A., Paolini, A. G., Govic, A., Hazi, A., Penman, J., & Kent, S. (2008). Anxiety-like behaviour in adult rats perinatally exposed to maternal calorie restriction. Behavioural Brain Research, 191(2), 164–172. 10.1016/j.bbr.2008.03.021

[47] Lumey, L. H., & Stein, A. D. (1997). In utero exposure to famine and subsequent fertility: The Dutch Famine Birth Cohort Study. American Journal of Public Health, 87(12), 1962–1966. 10.2105/ajph.87.12.1962

[48] Lumey, L., Stein, A. D., Kahn, H. S., van der Pal-de Bruin, K. M., Blauw, G., Zybert, P. A., & Susser, E. S. (2007). Cohort profile: The dutch hunger winter families study. International Journal of Epidemiology, 36(6), 1196–1204. 10.1093/ije/dym126

[49] Lutchman, J. M.F., Lutchman, S.A.F. & Brumberg, J.C. Disruption in Patterning in the Whisker-to-Barrel Cortex Pathway Alters Behavior. (2025). bioRxiv 2025.11.06.687024; doi: 10.1101/2025.11.06.687024

[50] Maggioli, E., McArthur, S., Mauro, C., Kieswich, J., Kusters, D. H. M., Reutelingsperger, C. P. M., Yaqoob, M., & Solito, E. (2015;2016). Estrogen protects the blood–brain barrier from inflammation-induced disruption and increased lymphocyte trafficking. Brain, Behavior, and Immunity, 51, 212–222. 10.1016/j.bbi.2015.08.020

[51] McRae, P. A., Rocco, M. M., Kelly, G., Brumberg, J. C., & Matthews, R. T. (2007). Sensory deprivation alters aggrecan and perineuronal net expression in the mouse barrel cortex. Journal of Neuroscience, 27(20), 5405–5413. 10.1523/jneurosci.5425-06.2007

[52] Medina-Aguirre, I., Gutiérrez-Ospina, G., Hernández-Rodríguez, J., Boyzo, A., & Manjarrez-Gutiérrez, G. (2007). Development of 5-HT_1B_, Sert and thalamo-cortical afferents in early nutritionally restricted rats: An emerging explanation for delayed barrel formation. International Journal of Developmental Neuroscience, 26(2), 225–231. 10.1016/j.ijdevneu.2007.12.002

[53] Milanova, I. V., Kalsbeek, M. J., Wang, X.-L., Korpel, N. L., Stenvers, D. J., Wolff, S. E., de Goede, P., Heijboer, A. C., Fliers, E., la Fleur, S. E., Kalsbeek, A., & Yi, C.-X. (2019). Diet-induced obesity disturbs microglial immunometabolism in a time-of-day manner. Frontiers in Endocrinology, 10. 10.3389/fendo.2019.00424

[54] Mao, J., Zhang, X., Sieli, P. T., Falduto, M. T., Torres, K. E., Rosenfeld, C. S., & Roberts, R. M. (2010). Contrasting effects of different maternal diets on sexually dimorphic gene expression in the murine placenta. Proceedings of the National Academy of Sciences - PNAS, 107(12), 5557–5562. doi:10.1073/pnas.1000440107

[55] Nätt, D., Barchiesi, R., Murad, J., Feng, J., Nestler, E. J., Champagne, F. A., & Thorsell, A. (2017). Perinatal malnutrition leads to sexually dimorphic behavioral responses with associated epigenetic changes in the mouse brain. Scientific Reports, 7(1), 11082–14. doi:10.1038/s41598-017-10803-2

[56] Nissen, J. C. (2017). Microglial function across the spectrum of age and gender. International Journal of Molecular Sciences, 18(3), 561. 10.3390/ijms18030561

[57] O’Leary, T. P., Gunn, R. K., & Brown, R. E. (2013). What are we measuring when we test strain differences in anxiety in mice? Behavior Genetics, 43(1), 34–50. 10.1007/s10519-012-9572-8

[58] Olmedillas del Moral, M., Fröhlich, N., Figarella, K., Mojtahedi, N., & Garaschuk, O. (2020). Effect of caloric restriction on the in vivo functional properties of aging microglia. Frontiers in Immunology, 11. 10.3389/fimmu.2020.00750

[59] Ortiz-Valladares, M., Torrero, C., Regalado, M., & Salas, M. (2018). Late-emerging effects of perinatal undernutrition in neuronal limbic structures underlying the maternal response in the rat. Brain Research, 1700, 31–40. 10.1016/j.brainres.2018.06.033

[60] Painter, R. C., Osmond, C., Gluckman, P., Hanson, M., Phillips, D. I. W., & Roseboom, T. J. (2008). Transgenerational effects of prenatal exposure to the Dutch famine on neonatal adiposity and health in later life. BJOG: An International Journal of Obstetrics & Gynaecology, 115(10), 1243–1249. 10.1111/j.1471-0528.2008.01822.x

[61] Paolicelli, R. C., Bolasco, G., Pagani, F., Maggi, L., Scianni, M., Panzanelli, P., Giustetto, M., Ferreira, T. A., Guiducci, E., Dumas, L., Ragozzino, D., & Gross, C. T. (2011). Synaptic pruning by microglia is necessary for normal brain development. Science, 333(6048), 1456–1458. 10.1126/science.1202529

[62] Paylor, J. W., Wendlandt, E., Freeman, T. S., Greba, Q., Marks, W. N., Howland, J. G., & Winship, I. R. (2018). Impaired cognitive function after perineuronal net degradation in the medial prefrontal cortex. Eneuro, 5(6), ENEURO.0253-18.2018. 10.1523/ENEURO.0253-18.2018

[63] Ramirez, D., & Haas, S.A. Windows of Vulnerability: Consequences of Exposure Timing during the Dutch Hunger Winter. Popul Dev Rev. (2022 Dec), 48(4), 959–989. doi: 10.1111/padr.12513. Epub 2022 Sep 14. PMID: 37063488; PMCID: PMC10087479

[64] Reichelt, A. C., Lemieux, C. A., Princz-Lebel, O., Singh, A., Bussey, T. J., & Saksida, L. M. (2021). Age-dependent and region-specific alteration of parvalbumin neurons, perineuronal nets and microglia in the mouse prefrontal cortex and hippocampus following obesogenic diet consumption. Scientific Reports, 11(1). 10.1038/s41598-021-85092-x

[65] Reyes-Castro, L. A., Rodriguez, J. S., Charco, R., Bautista, C. J., Larrea, F., Nathanielsz, P. W., & Zambrano, E. (2011). Maternal protein restriction in the rat during pregnancy and/or lactation alters cognitive and anxiety behaviors of female offspring. International Journal of Developmental Neuroscience, 30(1), 39–45. 10.1016/j.ijdevneu.2011.10.002

[66] Reyes-Castro, L. A., Rodriguez, J. S., Rodríguez-González, G. L., Chavira, R., Bautista, C. J., McDonald, T. J., Nathanielsz, P. W., & Zambrano, E. (2012). Pre- and/or postnatal protein restriction developmentally programs affect and risk assessment behaviors in adult male rats. Behavioural Brain Research, 227(2), 324–329. 10.1016/j.bbr.2011.06.008

[67] Rincel, M., Lépinay, A. L., Janthakhin, Y., Soudain, G., Yvon, S., Da Silva, S., Joffre, C., Aubert, A., Séré, A., Layé, S., Theodorou, V., Ferreira, G., & Darnaudéry, M. (2017). Maternal high-fat diet and early life stress differentially modulate spine density and dendritic morphology in the medial prefrontal cortex of juvenile and adult rats. Brain Structure and Function, 223(2), 883–895. 10.1007/s00429-017-1526-8

[68] Romero, R. D., & Chen, W.-J. A. (2004). Gender-related response in open-field activity following developmental nicotine exposure in rats. Pharmacology Biochemistry and Behavior, 78(4), 675–681. 10.1016/j.pbb.2004.04.033

[69] Roshankhah, S., Abdolmaleki, A., Jalili, C., & Salahshoor, M. R. (2019). Does high protein diets effects on the cornu ammonis 1 neurons in male rats? JOURNAL OF CLINICAL AND DIAGNOSTIC RESEARCH. 10.7860/jcdr/2019/42347.13127

[70] Schulz, L. C. (2010). The Dutch Hunger Winter and the developmental origins of health and disease. Proceedings of the National Academy of Sciences, 107(39), 16757–16758. 10.1073/pnas.1012911107

[71] Shi, W., Wei, X., Wang, X., Du, S., Liu, W., Song, J., & Wang, Y. (2019). Perineuronal nets protect long-term memory by limiting activity-dependent inhibition from parvalbumin interneurons. Proceedings of the National Academy of Sciences - PNAS, 116(52), 27063–27073. 10.1073/pnas.1902680116

[72] Smith, B. L., & Reyes, T. M. (2017). Offspring neuroimmune consequences of maternal malnutrition: Potential mechanism for behavioral impairments that underlie metabolic and neurodevelopmental disorders. Frontiers in Neuroendocrinology, 47, 109–122. 10.1016/j.yfrne.2017.07.007

[73] Sorg, B. A., Berretta, S., Blacktop, J. M., Fawcett, J. W., Kitagawa, H., Kwok, J. C. F., & Miquel, M. (2016). Casting a wide net: Role of perineuronal nets in neural plasticity. The Journal of Neuroscience, 36(45), 11459–11468. 10.1523/jneurosci.2351-16.2016

[74] Spencer, S. J. (2013). Perinatal nutrition programs neuroimmune function long-term: mechanisms and implications. Frontiers in Neuroscience, 7. 10.3389/fnins.2013.00144

[75] St Clair, D., He, L., Sham, P., Feng, G., Gu, N., Zheng, X., Zhang, F., Fang, Y., Yu, Y., Wang, P., & Xu, M. (2005). Rates of adult schizophrenia following prenatal exposure to the Chinese famine of 1959-1961. JAMA, 294(5), 557. 10.1001/jama.294.5.557

[76] Steger, R., Kamal, A., Lutchman, S., Intrabartolo, L., Sohail, R., & Brumberg, J. C. (2014). Chronic caffeine ingestion causes microglia activation, but not proliferation in the healthy brain. Brain Research Bulletin, 106, 39–46. 10.1016/j.brainresbull.2014.05.004

[77] Susser, E., Hoek, H. W., & Brown, A. (1998). Neurodevelopmental disorders after prenatal famine: The story of the Dutch Famine Study. American Journal of Epidemiology, 148(11), 1135–1139. 10.1093/oxfordjournals.aje.a009597

[78] Tapia-González, S., García-Segura, L. M., Tena-Sempere, M., Frago, L. M., Castellano, J. M., Fuente-Martín, E., García-Cáceres, C., Argente, J., & Chowen, J. A. (2011). Activation of microglia in specific hypothalamic nuclei and the cerebellum of adult rats exposed to neonatal overnutrition. Journal of Neuroendocrinology, 23(4), 365–370. 10.1111/j.1365-2826.2011.02113.x

[79] Teng, L.-L., Lu, G.-L., Chiou, L.-C., Lin, W.-S., Cheng, Y.-Y., Hsueh, T.-E., Huang, Y.-C., Hwang, N.-H., Yeh, J.-W., Liao, R.-M., Fan, S.-Z., Yen, J.-H., Fu, T.-F., Tsai, T.-F., Wu, M.-S., & Wang, P.-Y. (2019). Serotonin receptor HTR6-mediated mtorc1 signaling regulates dietary restriction–induced memory enhancement. PLOS Biology, 17(3). 10.1371/journal.pbio.2007097

[80] Thameem Dheen, S., Kaur, C., & Ling, E.-A. (2007). Microglial activation and its implications in the brain diseases. Current Medicinal Chemistry, 14(11), 1189–1197. 10.2174/092986707780597961

[81] Tiwari-Woodruff, S., & Voskuhl, R. R. (2009). Neuroprotective and anti-inflammatory effects of estrogen receptor ligand treatment in mice. Journal of the Neurological Sciences, 286(1), 81–85. 10.1016/j.jns.2009.04.023

[82] Ueno, H., Suemitsu, S., Okamoto, M., Matsumoto, Y., & Ishihara, T. (2017). Sensory experience-dependent formation of perineuronal nets and expression of cat-315 immunoreactive components in the mouse somatosensory cortex. Neuroscience, 355, 161–174. 10.1016/j.neuroscience.2017.04.041

[83] van de Looij, Y., Larpin, C., Cabungcal, J.-H., Sanches, E. F., Toulotte, A., Do, K. Q., & Sizonenko, S. V. (2019). Nutritional intervention for developmental brain damage: Effects of lactoferrin supplementation in hypocaloric induced intrauterine growth restriction rat pups. Frontiers in Endocrinology, 10. 10.3389/fendo.2019.00046

[84] Vegeto, E., Benedusi, V., & Maggi, A. (2008). Estrogen anti-inflammatory activity in brain: A therapeutic opportunity for menopause and neurodegenerative diseases. Frontiers in Neuroendocrinology, 29(4), 507–519. 10.1016/j.yfrne.2008.04.001

[85] Wang, D., & Fawcett, J. (2012). The perineuronal net and the control of CNS plasticity. Cell and Tissue Research, 349(1), 147–160. 10.1007/s00441-012-1375-y

[86] Winther, G., Elfving, B., Müller, H. K., Lund, S., & Wegener, G. (2018). Maternal high-fat diet programs offspring emotional behavior in adulthood. Neuroscience, 388, 87–101. 10.1016/j.neuroscience.2018.07.014

[87] Yin, Z., Raj, D. D., Schaafsma, W., van der Heijden, R. A., Kooistra, S. M., Reijne, A. C., Zhang, X., Moser, J., Brouwer, N., Heeringa, P., Yi, C., van Dijk, G., Laman, J. D., Boddeke, E. W. G. M., & Eggen, B. J. L. (2018). Low-fat diet with caloric restriction reduces white matter microglia activation during aging. Frontiers in Molecular Neuroscience, 11, 65–65. 10.3389/fnmol.2018.00065

[88] Zhang, Y., Li, N., Yang, J., Zhang, T., & Yang, Z. (2010). Effects of maternal food restriction on physical growth and neurobehavior in newborn wistar rats. Brain Research Bulletin, 83(1-2), 1–8. 10.1016/j.brainresbull.2010.06.005

[89] Zhao, R., Zhao, M., & Xu, Z. The effects of differing resistance training modes on the preservation of bone mineral density in postmenopausal women: a meta-analysis. Osteoporos Int. 2015 May;26(5):1605–18. doi: 10.1007/s00198-015-3034-0. Epub 2015 Jan 21. PMID: 25603795

