## Supplementary figures and images for "Prenatal Caloric Restriction Reduces Perineuronal Net Density, Alters Microglial and Neuronal Phenotypes, and Decreases Open-Field Activity"

### Supplemental Figure 1

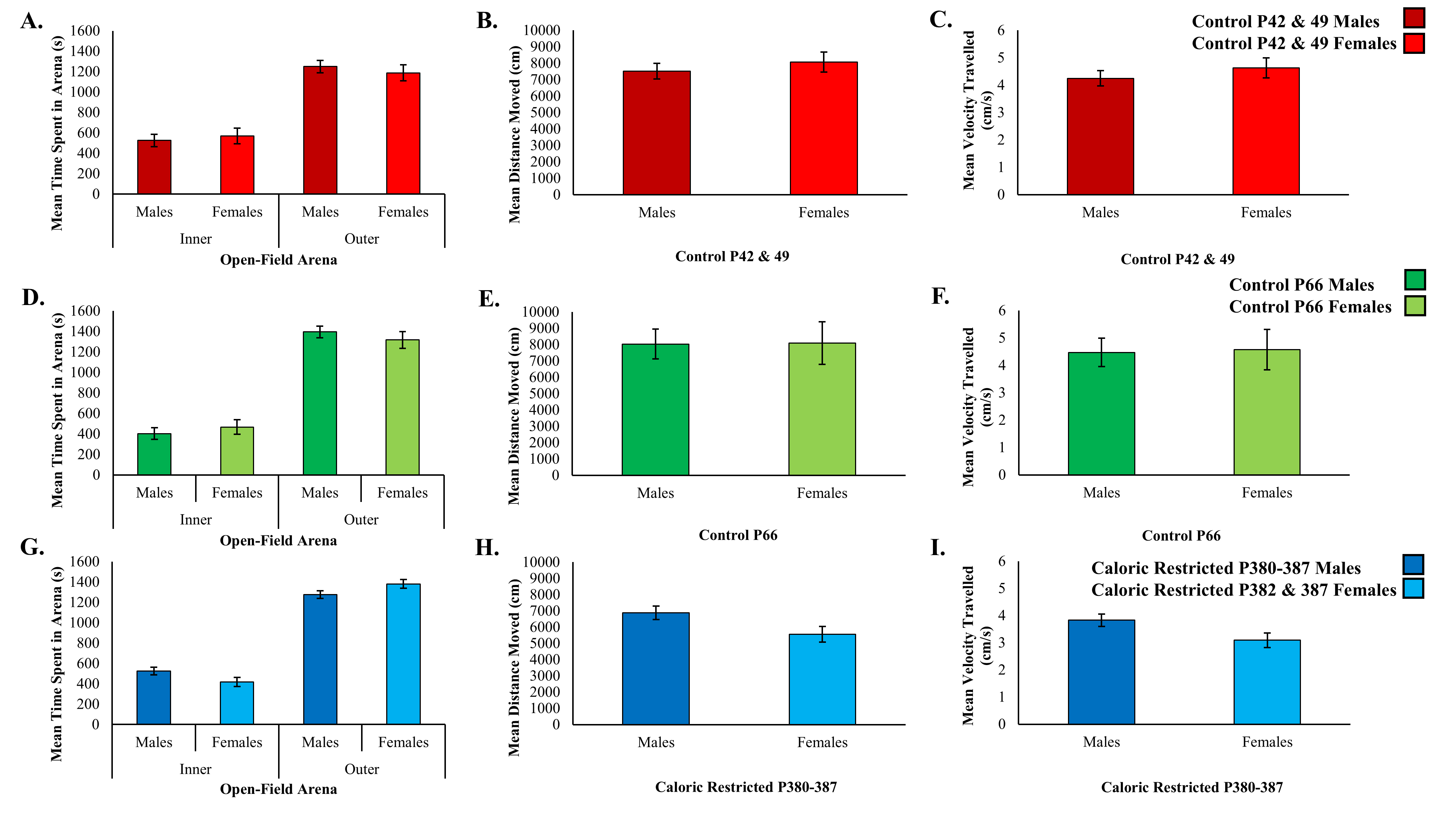

### Supplemental Figure 2

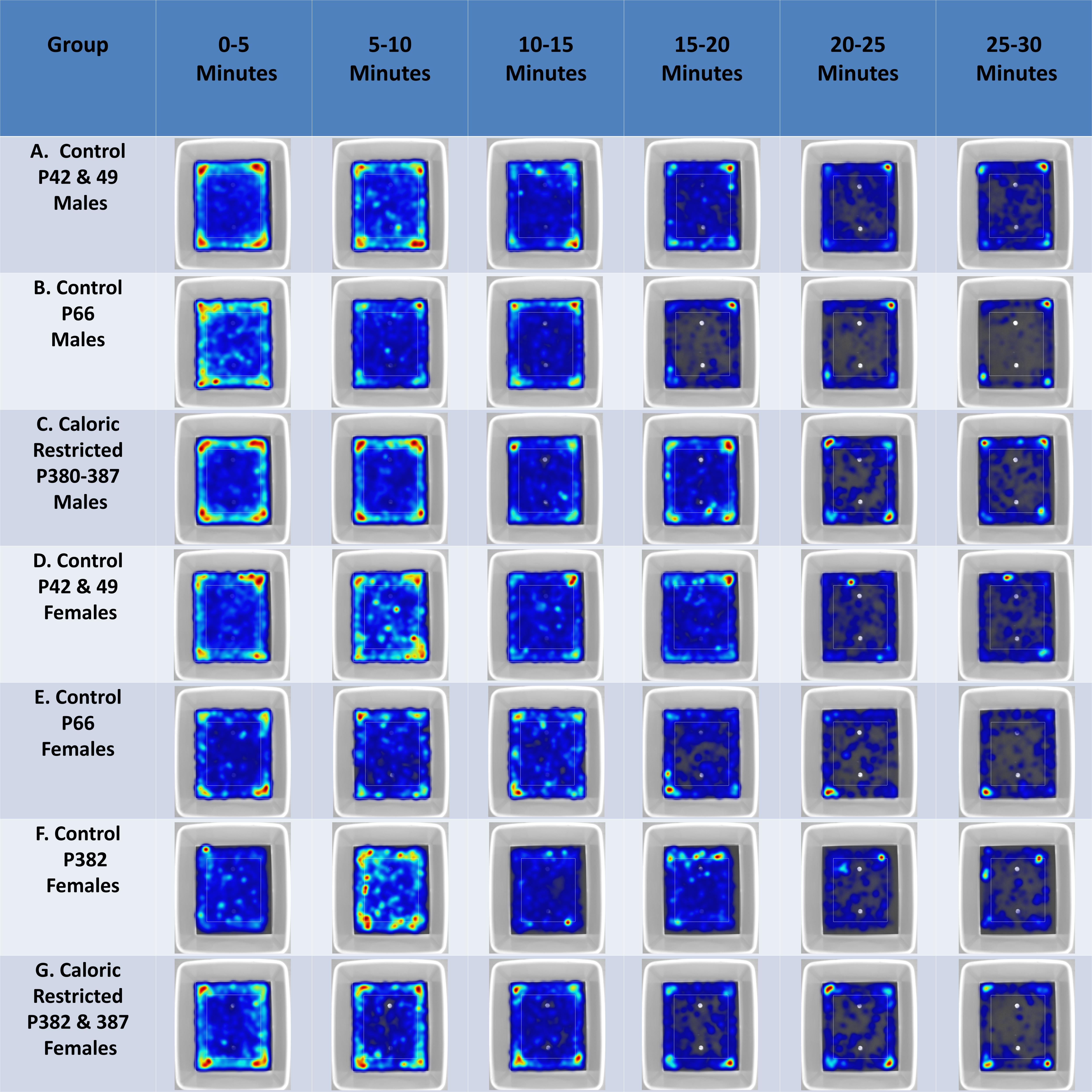

### Supplemental Figure 3

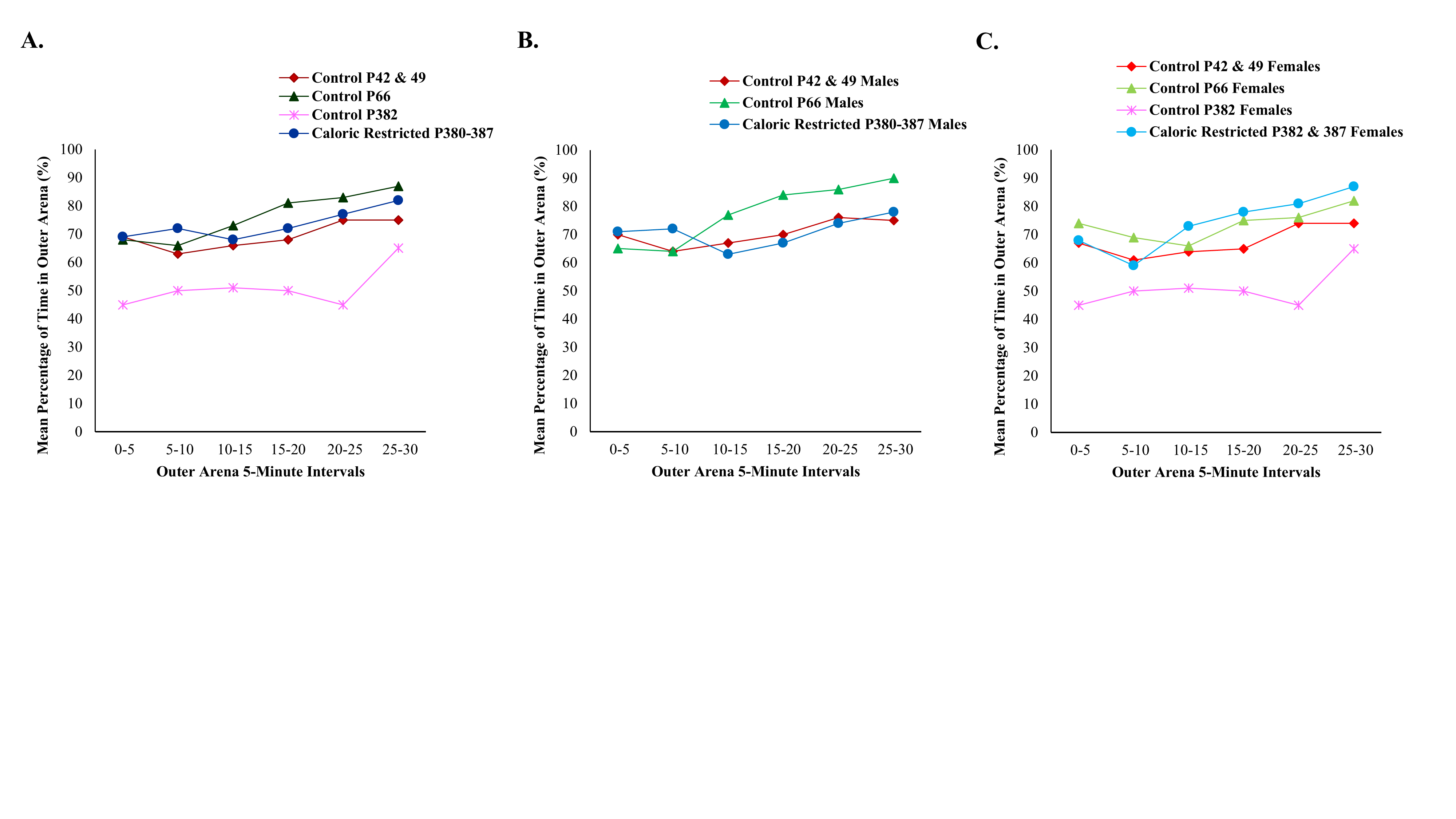

### Supplemental Figure 5

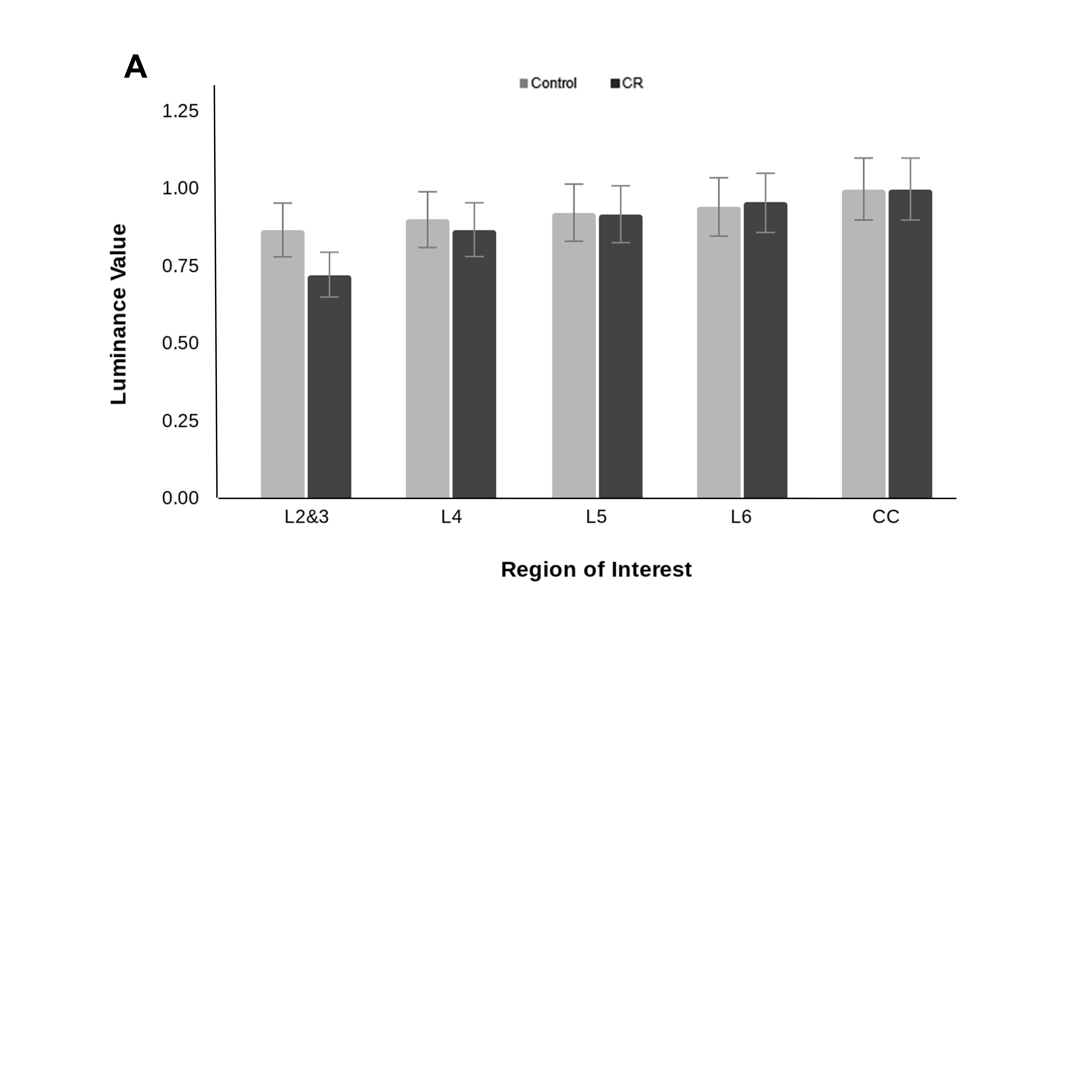

### Supplemental Figure 6

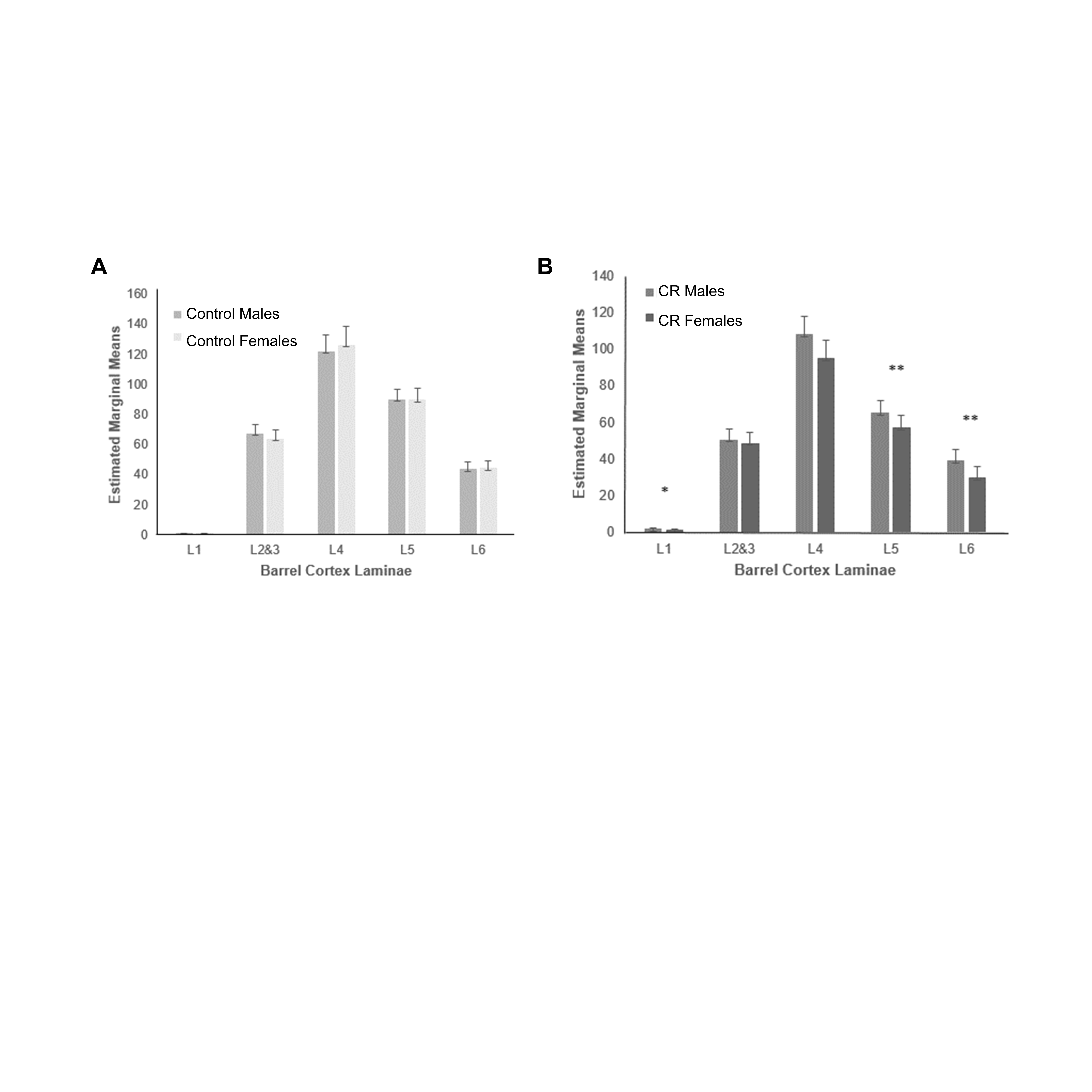

### Supplemental Figure 7

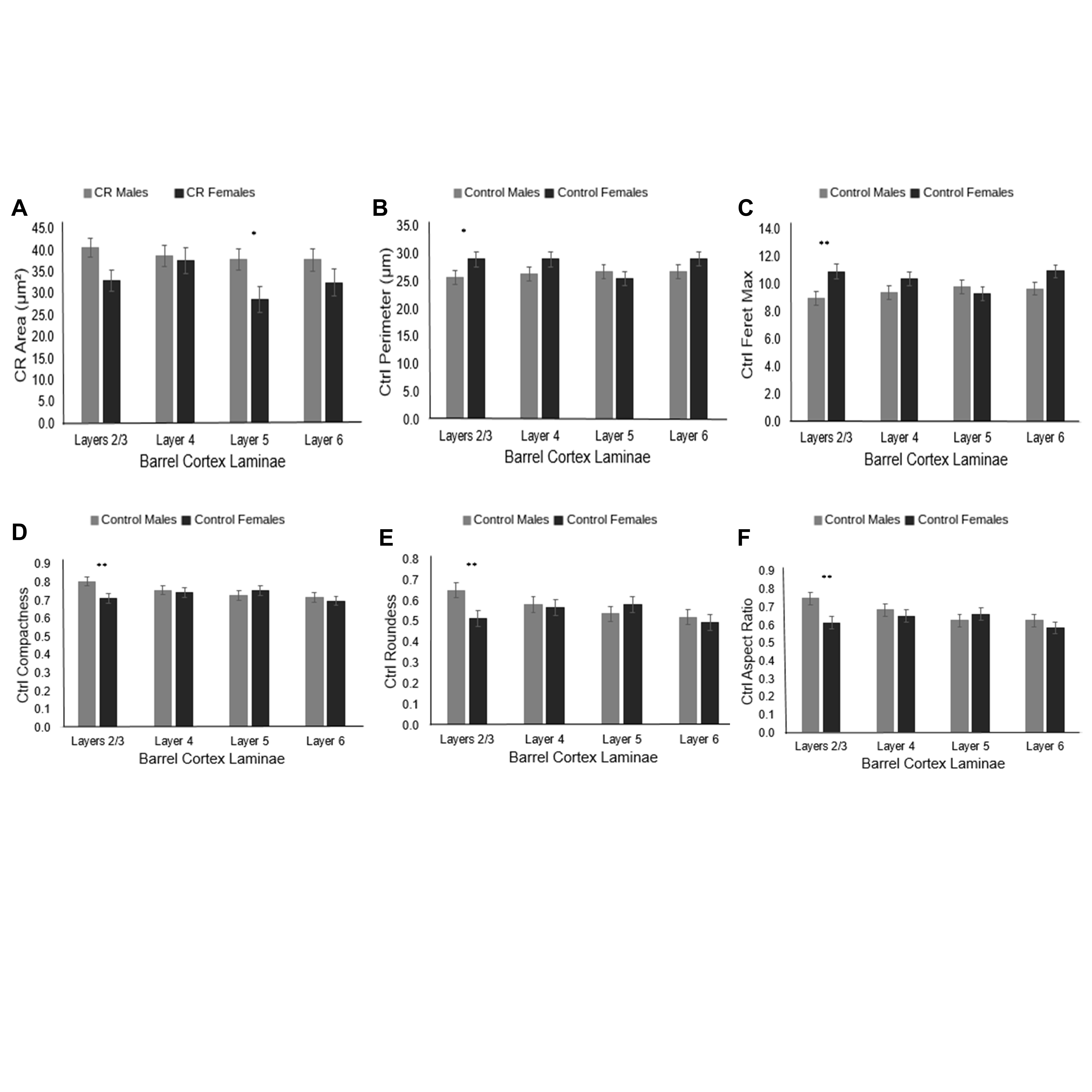

### Supplemental Figure 8

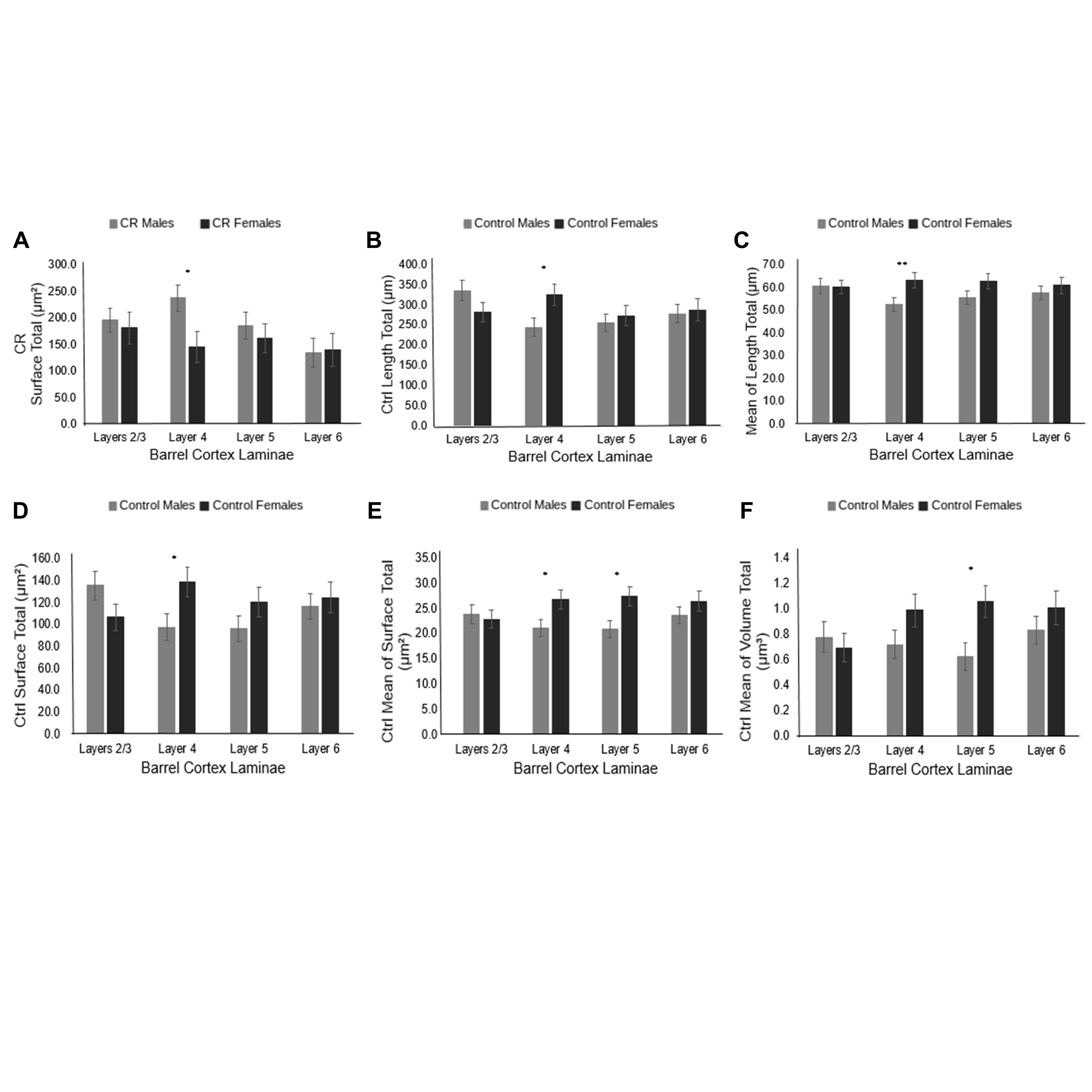
