## Supplemental Figure Legends for "Prenatal Caloric Restriction Reduces Perineuronal Net Density, Alters Microglial and Neuronal Phenotypes, and Decreases Open-Field Activity"

Supplemental Figure 1. Graphs illustrating the mean time, distance moved, and velocity travelled in the open-field arena. (a) a comparison of the times spent by control P42 & 49 males ($N = 10$) and females ($N = 6$) in the open-field. (b) a comparison of the distances moved by control P42 & 49 males and females in the open-field. (c) a comparison of the velocities travelled by control P42 & 49 males and females in the open-field. (d) a comparison of the times spent by control P66 males ($N = 6$) and females ($N = 3$) in the open-field. (e) a comparison of the distances moved by control P66 males and females in the open-field. (f) a comparison of the velocities travelled by control P66 males and females in the open-field. (g) a comparison of the times spent by prenatal CR P380-387 males ($N = 12$) and prenatal CR P382 & 387 females ($N = 9$) in the open-field. (h) a comparison of the distances moved by prenatal CR P380-387 males and P382 & 387 females in the open-field. (iI) a comparison of the velocities travelled by prenatal CR P380-387 males and P382 & 387 females in the open-field. Bars represent population means. Error bars are set at a 95% confidence interval. There were no significant interactions between male and female animals.

Supplemental Figure 2. Heat maps representing the mean time mice in each treatment and gender condition spent in the open-field arena across the six five-minute time intervals. (a) heat maps showing the mean merging method of control P42 & 49 males ($N = 10$) across the six five-minute time intervals. (b) heat maps showing the mean merging method of control P66 males ($N = 6$) across the six five-minute time intervals. (c) heat maps showing the mean merging method of prenatal CR P380-387 males ($N = 12$) across the six five-minute time intervals. (d) heat maps showing the mean merging method of control P42 & 49 females ($N = 6$) across the six five-minute time intervals. (e) heat maps showing the mean merging method of control P66 females ($N = 3$) across the six five-minute time intervals. (f) heat maps showing the mean merging method of control P382 females ($N = 7$) across the six five-minute time intervals. (g) heat maps showing the mean merging method of prenatal CR P382 & 387 females ($N = 9$) across the six five-minute time intervals.

Supplemental Figure 3. Graphs depicting the time spent in the outer arena of the open-field arena during the six five-minute time intervals. (a) a comparison of the percentage of time each treatment condition (Control P42 & 49 $N = 16$, Control P66 $N = 9$, Control P382 N = 7, and prenatal CR P380-387 $N = 21$ animals) spent in the outer arena across the six five-minute time intervals. (b) a comparison of the percentage of time male mice (Control P42 & 49 $N = 10$, Control P66 $N = 6$, and prenatal CR P380-387 $N = 12$) spent in the outer arena across treatment conditions during the six five-minute time intervals. (c) a comparison of the percentage of time female mice (Control P42 & 49 $N = 6$, Control P66 $N = 3$, Control P382 $N = 7$, and prenatal CR P382 & 387 $N = 9$) spent in the outer arena across treatment conditions during the six five-minute time intervals. No error bars were shown so the lines in the graphs would not be obscured.

Supplemental Figure 4. Graphs illustrating the mean distances moved and velocities travelled across treatment conditions and genders in the open-field arena during the six five-minute time intervals. (a) a comparison of the times spent by control P42 & 49 ($N = 16$), control P42 & 49 males ($N = 10$), and control P42 & 49 females ($N = 6$) in the open-field across the six five-minute time intervals. (b) a comparison of the times spent by control P66 ($N = 9$), control P66 males ($N = 6$), and control P66 females ($N = 3$) in the open-field across the six five-minute time intervals. (c) a comparison of the times spent by the prenatal CR P380-387 ($N = 21$), prenatal CR P380-387 males ($N = 12$), and prenatal CR P382 & 387 females ($N = 9$) treatment condition in the open-field across the six five-minute time intervals. (d) a comparison of the distance moved by control P42 & 49 mice ($N = 16$), control P42 & 49 males ($N = 10$), and control P42 & 49 females ($N = 6$) in the open-field across the six five-minute time intervals. (e) a comparison of the distance moved by control P66 mice ($N = 9$), control P66 males ($N = 6$) and control P66 females ($N = 3$) in the open-field across the six five-minute time intervals. (f) a comparison of the distance moved by prenatal CR P380-387 mice ($N = 21$), prenatal CR P380-387 males ($N = 12$), and prenatal CR P382 & 387 females ($N = 9$) treatment condition in the open-field across the six five-minute time intervals. (g) a comparison of the velocity travelled by control P42 & 49 mice ($N = 16$), control P42

& 49 males ($N = 10$), and control P42 & 49 females ($N = 6$) treatment condition in the open-field across the six five-minute time intervals. (h) a comparison of the velocity travelled by control P66 mice ($N = 9$), control P66 males ($N = 6$), and control P66 females ($N = 3$) in the open-field across the six five-minute time intervals. (i) a comparison of the velocity travelled by prenatal CR P380-387 mice ($N = 21$), prenatal CR P380-387 males ($N = 12$), and prenatal CR P382 & 387 females ($N = 9$) in the open-field across the six five-minute time intervals. No error bars were shown so the lines in the graphs would not be obscured. Different markers were used to differentiate mean time points and to distinguish the treatment conditions and genders.

Supplemental Figure 5. Luminance measurements taken from the Iba-1-stained barrel cortex confirmed that there was no significance in microglia density between layers or treatment conditions. Data for luminance was analyzed from 7 experimental and 10 control mice , using a single tissue slice per animal. Bars represent the brightness of each region of interest, which was normalized to the white matter of the corpus callosum. Error bars are set at 95% confidence intervals; * $p < 0.05$, ** $p < 0.01$, *** $p < 0.001$, **** $p < 0.0001$.

Supplemental Figure 6. PNN density did not differ between control animals, but did between prenatally calorically restricted animals. To establish a baseline, PNN density was compared for control males and females and for prenatally calorically restricted males and females. (a) the averaged PNN density did not significantly differ between control males ($N = 7$) and control females ($N = 6$). (b) PNN differed significantly between prenatally calorically restricted males ($N = 10$) and restricted females ($N = 9$), with restricted females being more affected. At P30, laminae 1, 5, and 6 in prenatally calorically restricted females displayed a lessened density of PNNs of at least $p < 0.05$. Bars represent population means. Error bars are set at a 95% confidence interval; * $p < 0.05$, ** $p < 0.01$, *** $p < 0.001$, **** $p < 0.0001$.

Supplemental Figure 7. Microglia somata were compared between prenatally calorically restricted males and females and control males and females. Microglia soma were compared between restricted ($N = 3$)

males and females ($N = 4$) and control males ($N = 5$) and females ($N = 5$). (a) layer 5 soma of prenatally calorically restricted females had a significantly smaller area compared to restricted layer 5 male soma. Control female soma had an increased (b) soma perimeter and (c) soma ferret max compared to control male soma. Control female soma had a smaller (d) compactness, (e) roundness, and (f) aspect ratio compared to control male soma. Bars represent population means. Error bars are set at a 95% confidence interval; * $p < 0.05$, ** $p < 0.01$, *** $p < 0.001$, **** $p < 0.0001$.

Supplemental Figure 8. Microglia processes were compared between prenatally calorically restricted males and females and control males and females. Microglia processes were compared between restricted ($N = 3$) males and females ($N = 4$) and control males ($N = 5$) and females ($N = 5$). (a) prenatal caloric restriction resulted in processes with a smaller surface total in restricted females compared to restricted males. Control female processes had significantly greater (b) length totals and (c) mean length totals, (d) surface totals and (e) mean surface totals, and (f) mean volume totals. Bars represent population means. Error bars are set at a 95% confidence interval; * $p < 0.05$, ** $p < 0.01$, *** $p < 0.001$, **** $p < 0.0001$.
